# Mechanism of translocon switching during multipass membrane protein insertion

**DOI:** 10.64898/2026.12.21.775854

**Authors:** Zhong Yan Gan, Ramanujan S. Hegde

## Abstract

The transmembrane domains (TMDs) of multipass membrane proteins are co-translationally inserted into the lipid bilayer by one of two routes: direct membrane insertion adjacent to an insertase within the multipass translocon (MPT) or passage through the Sec61 translocation channel. TMD triage to the appropriate factor is crucial for multipass protein biogenesis, but the basis of factor selection is unclear. Here, we determine the rules and mechanisms by which a nascent membrane protein dynamically re-organises the ribosome-MPT complex to route different TMDs to the appropriate factor for insertion. This re-organisation can even involve temporary detachment of the ribosome from the membrane, sometimes requiring SRP-mediated re-targeting for downstream TMD insertion. These insights lead to a mechanistic framework that accounts for the topogenesis of most major classes of human multipass membrane proteins, which we then use to demonstrate a new pharmacologic strategy to improve a membrane protein’s biogenesis via selective Sec61 blockade.

## Introduction

The human genome contains over 2,600 multipass membrane proteins whose correct membrane insertion, folding, and assembly are crucial for cell homeostasis and function^1,2^. They are topologically diverse, varying widely in the number of transmembrane domains (TMDs), their hydrophobicity, the length and properties of inter-TMD loops, and TMD-flanking charged amino acids (aa)^1,3^. A single insertion pathway or mechanism cannot handle this diversity. Instead, most multipass proteins use one or both of two major types of insertion machinery: one centred around the Oxa1 family of insertases and the other centred around the Sec61 family of protein translocation channels^4,5^. How nascent multipass proteins are dynamically routed to the relevant machinery for insertion of each region of a topologically complex protein is incompletely understood.

The central theme that has emerged is that TMDs flanked by a short translocated soluble domain (usually <15 aa, ∼50 aa limit) are typically inserted by an Oxa1 family member, whereas TMDs flanked by a long translocated domain (>50 aa, usually much longer) are inserted by a Sec61 family member^6–15^. Long domains require Sec61 because it contains a gated aqueous channel through which any length of unfolded protein can pass once translocation has been initiated by a preceding TMD^16,17^. By contrast, Oxa1 family insertases do not have a channel, and instead have a hydrophilic vestibule that thins the adjacent membrane and lowers the energy barrier for soluble domain translocation^4,18–27^. The barrier to soluble domain translocation can be overcome for a short segment of polypeptide by coupling its translocation to the energetically favourable membrane insertion of an adjacent hydrophobic TMD^28–30^. Soluble segments longer than ∼50 aa typically pose too high a barrier to translocation for this mechanism.

Most TMDs of multipass proteins are inserted in pairs. Two TMDs separated by a short translocated domain are thought to insert together in a concerted fashion via an Oxa1 family member^31^. If the translocated domain between adjacent TMDs is long, they insert in succession through Sec61, with the first TMD initiating translocation and the second TMD terminating translocation^16,32,33^. Bioinformatic and biochemical analyses indicate that the TMDs in closely spaced pairs tolerate remarkably high hydrophilic character, probably because they insert as a unit^1,3,31,34,35^. By contrast, TMDs that initiate or terminate Sec61-mediated translocation must be substantially more hydrophobic^34,36,37^. Terminal TMDs whose free flanking terminus is translocated to the ER lumen are inserted singly, not pairwise, to either initiate or end biogenesis^8,12,38^.

At the mammalian ER, the primary Oxa1 family member that acts co-translationally is GEL, a heterodimeric complex that assembles with two other complexes called PAT and BOS adjacent to a ribosome-bound Sec61 channel^26,39–41^. This structure, called the multipass translocon (MPT), assembles on the ribosome shortly after multipass proteins have inserted one or two TMDs^26,41^. Another Oxa1 family member, a nine-protein complex called EMC, can be recruited dynamically to the MPT at later points during biogenesis and can serve as a chaperone for incompletely assembled TMD bundles or act as an insertase for some TMDs^42^.

Once the MPT has been recruited by the initial TMD(s) of a multipass protein, subsequent pairs of TMDs either insert behind Sec61 into a lipid-filled cavity lined by PAT, GEL, and BOS, or engage Sec61 and pass into the membrane via a front-side lateral gate. Structural and crosslinking studies of the MPT engaged with the first three TMDs of the GPCR Rhodopsin (Rho) showed that all three TMDs are located in the lipid-filled cavity behind a closed Sec61^26^. Furthermore, Sec61 was prevented from opening by the PAT subunit CCDC47, which wedges two “latch helices” between Sec61 and the ribosome and partially occludes nascent chain access to Sec61’s channel^26,43^. Thus, the next TMD(s) emerge into an MPT with a locked and sterically occluded Sec61 channel.

However, the translocation machinery cannot “know” what will emerge next from the ribosome or what factors will be needed for its translocation. Because the substrate preferences and limitations of the Oxa1 family and Sec61 family are different, they are often not interchangeable. For example, a closely spaced TMD pair usually cannot use Sec61 because one or both TMDs are too hydrophilic^1,31^. Conversely, a distantly spaced pair of TMDs cannot use Oxa1 because it lacks a channel for translocation of the intervening soluble domain^26,44^. For this reason, cells must dynamically interpret a nascent multipass protein as it emerges from a translating ribosome and route its successive TMDs to the appropriate factor for insertion. How this is accomplished is not known.

To understand TMD triage within the MPT, we began with the well-defined and structurally characterised Rho(TMD1-3) intermediate^26^ and asked how the features of what emerges next from the ribosome influence substrate translocation. Our findings not only define the rules of how key topologic features of a substrate control the translocation machinery, but also suggest mechanisms by which this occurs. Importantly, we reveal how the MPT handles both long and short cytosolic and translocated loops to ensure that the substrate is triaged appropriately. Finally, we show that despite these mechanisms, inappropriate triage nonetheless occurs, and we provide proof-of-principle that such errors can be pharmacologically avoided by small molecule Sec61 inhibitors.

## Results

### Context of an internal TMD determines its insertion mechanism

Using Rho(TMD1-3) as a model MPT-engaged multipass substrate (Fig. 1A), we investigated how a subsequent TMD is triaged between the Sec61 channel for long-domain translocation versus the MPT cavity for short-domain translocation. The well-studied N_cyt_ TMD from ASGR1^45,46^ was installed as a model TMD4 10 aa downstream of Rho(TMD1-3), followed by polypeptide segments of varying length from 30 to 230 aa. This downstream segment contained a glycosylation site to monitor TMD-mediated translocation.

**Figure 1.**
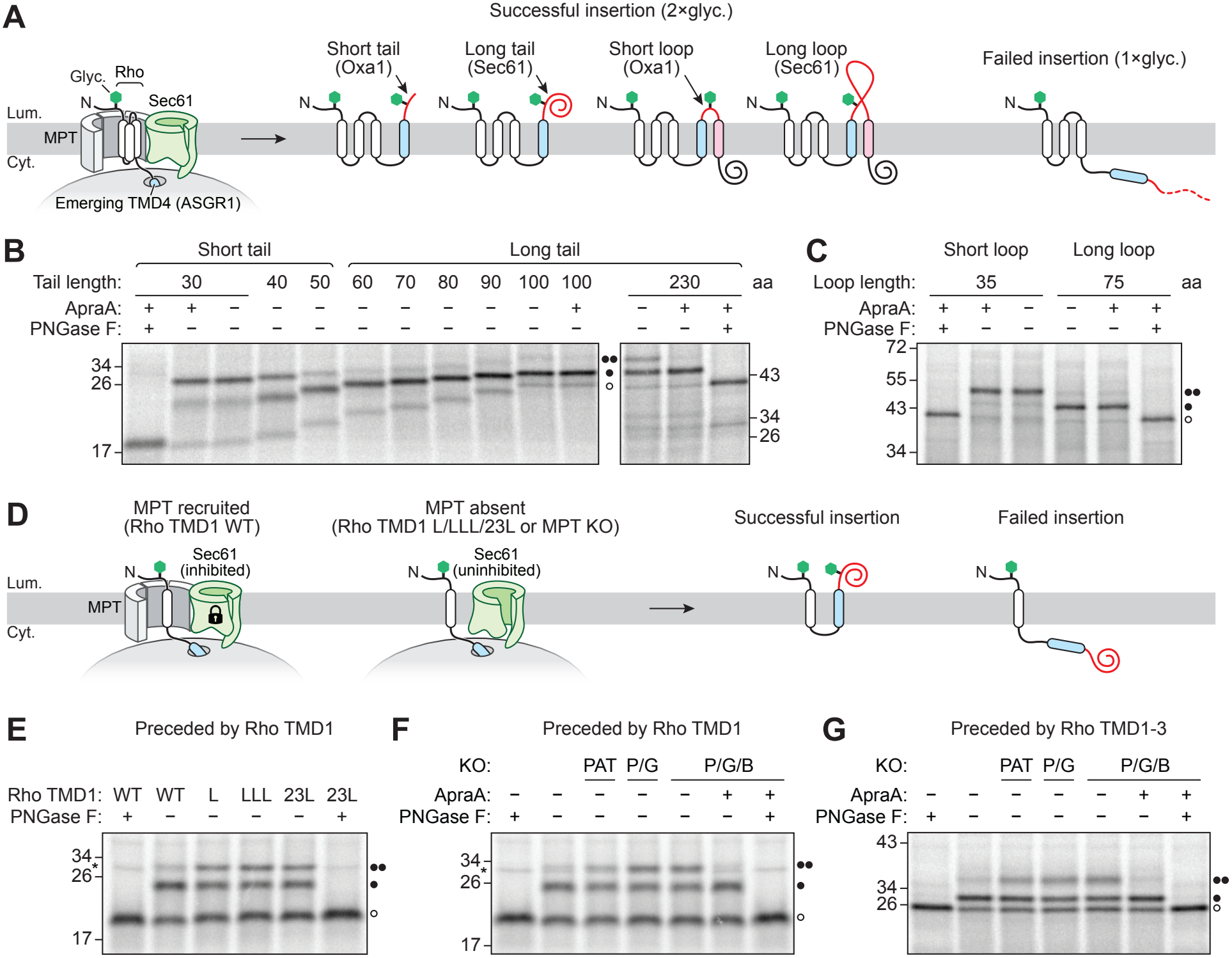
The MPT inhibits translocation through Sec61. A, Schematic depiction of the Rho(TMD1-3) constructs used for insertion assays in this figure. The left diagram shows Rho(TMD1-3) at the point when the first three TMDs have just been inserted into the cavity of the MPT (grey), which resides adjacent to a closed Sec61 complex (green). Depending on the construct, the Rho(TMD1-3) module is followed downstream by a 10 aa cytosolic loop (derived from residues 353-362 of MDR1), the TMD of ASGR1 (TMD4; blue) and either a short or long tail, or a short or long loop followed by a second ASGR1 TMD (TMD5; pink). These tails and loops are in red. Membrane-inserted Rho(TMD1-3) is glycosylated near the N-terminus (glyc.; green hexagon). Insertion of TMD4 is monitored by additional glycosylation of the downstream translocated tail or loop, resulting in two glycans (centre). Failed TMD4 insertion results in just a single glycan at the N-terminus of the construct. See Methods and Tables 1 and 2 for construct details. B, C, Insertion of Rho(TMD1-3) constructs containing translocated tails (B) or loops (C) of varying lengths. ^35^S-methionine-labelled proteins were produced in rabbit reticulocyte lysate (RRL) in the presence of semi-permeabilised cells (SPCs). SPCs were pelleted and analysed by SDS-PAGE and autoradiography. Where indicated, 2 µM Apratoxin A (ApraA) was included during translation, and where indicated, samples were treated with PNGase F to confirm glycosylation. Open circles, filled circles, and two filled circles denote unglycosylated, singly glycosylated, and doubly glycosylated nascent chains, respectively. Molecular weight markers are in kDa. D, Diagram of Rho(TMD1) constructs. Constructs are similar to those in A-C but using only Rho TMD1 and a long (100 aa) C-terminal tail (red). Rho(TMD1) normally recruits the MPT. To prevent MPT recruitment, TMD1 was made more hydrophobic by introducing mutations N55L (L) or G51L/N55L/T58L (LLL), or by replacing TMD1 with 23 leucine residues (23L). Alternatively, SPCs were prepared from MPT knockout (KO) cells. E, Insertion of Rho(TMD1) constructs containing hydrophobic mutations into SPCs prepared from WT cells, as depicted in D. Pelleted SPCs were analysed. Asterisk indicates ubiquitinated unglycosylated nascent chain. F, Insertion analysis of Rho(TMD1) constructs into SPCs prepared from MPT KO cells. KOs of PAT alone (CCDC47 KO), PAT/GEL (CCDC47/TMCO1 double KO), and PAT/GEL/BOS (CCDC47/TMCO1/NCLN triple KO) are abbreviated as PAT, P/G and P/G/B, respectively. G, Identical to F, but using the Rho(TMD1-3) constructs instead.

**Table 1.** List of modules and descriptions for in vitro translation constructs in Table 2.

| **Module** | **Description** |
|---|---|
| HA-glyc | An HA-tag followed by the glycosylation motif NGT. |
| pPL-3×FLAG-VHP-glyc | Signal sequence of *Bos taurus* preprolactin (residues 1-31; pPL), followed by a 3×FLAG tag, the villin headpiece (VHP) from *Gallus gallus* Villin-1 (residues 792-826), and the glycosylation motif NGT. |
| Rho(TMD1-3)<br>Rho(TMD1-3+Xaa)<br>Rho(TMD1)<br>Rho(TMD1+Xaa)<br>Rho(23L) | Fragments of *Bos taurus* Rhodopsin (Rho) starting from V20 and ending at either I133 (TMD1-3), V61 (TMD1) or Q36 followed by 23 leucine residues (23L). Additional X amino acids (aa) immediately downstream of the last TMD are indicated if included. |
| MDR1(Xaa) | Fragments of *Homo sapiens* MDR1 of X amino acids (aa) starting from E353. Frequently used lengths are 10 aa (ending at A362), 100 aa (ending at S452) and 355 aa (ending at E707). |
| GS(Xaa) | GS linkers of X amino acids (aa), composed of one or more copies of the sequence GGSSGSGGSG. For mutations within the GS(10aa) sequence, the first and last residues are designated residues 1 and 10, respectively. |
| Sec61β(Xaa) | Fragments of *Homo sapiens* Sec61β of length X amino acids (aa) starting from M1. |
| ALFAtag(15aa)-KK | ALFA-tag sequence (PSRLEEELRRRLTEP) followed by two lysine residues. |
| ASGR1(TMD)<br>ASGR1(TMD+Xaa)<br>ASGR1(TMD+Xaa+TMD<sub>rep</sub>)<br>ASGR1(TMD+Xaa+TMD<sub>rep</sub>+Yaa) | Fragment of *Homo sapiens* ASGR1 containing the TMD (residues 41-61). Where indicated, a downstream segment of X amino acids (aa) is included, which includes the native glycosylation site N79. When Xaa was 15 aa in length, the segment comprises residues 62-71 joined to residues 92-96 and was too short to contain a glycosylation site. TMD<sub>rep</sub> denotes a repeat of the ASGR1 TMD of the indicated residue ranges. Yaa denotes a downstream segment of Y amino acids (aa) following from the last residue of Xaa. |
| ASGR1(40aa+TMD+Xaa) | Fragment of *Homo sapiens* ASGR1 including the N-terminal 40 aa (residues 1-40), the TMD (residues 41-61), and a downstream segment of X amino acids (aa). |
| KTN1(6aa+TMD+20aa) | Fragment of *Homo sapiens* KTN1 including the N-terminal 6 aa (residues 1-6), the TMD (residues 7-29), and a downstream segment of 20 aa (residues 30-49). |
| GGGGGCGG<br>GGGGGGGG | Glycine-rich sequences containing a single cysteine residue for CCDC47 crosslinking (GGGGGCGG) or without the cysteine as a control (GGGGGGGG). A 30 aa constant segment is produced when combined with the downstream uORF2(16 aa) and AAMLKV sequences (below), placing the cysteine residue 25 aa from the C-terminus. |
| uORF2(16aa) | A 16-amino-acid (aa) fragment of the uORF2 stalling sequence (MQPLVLSAKKLSSLLT) used solely as a spacer sequence. For mutations within this sequence, the first and last residues are designated residues 1 and 16, respectively. |
| MLKV<br>AAMLKV<br>ACMLKV | Sequences just prior to the stalling site that were introduced during PCR. MLKV was used when stalling translation using truncated mRNAs. AAMLKV and ACMLKV were used for eRF1-AAQ-mediated stalling with CCDC47 crosslinking. The final valine minimises peptidyl-tRNA hydrolysis. AA and AC were included for CCDC47 crosslinking to remove the native cysteine in the full 22-aa uORF2 sequence, and AC specifically introduces a cysteine at a desired position. |
| stop | Stop codon used either for translation termination or for translation stalling using eRF1-AAQ. |
| trunc | Truncated mRNA used for translation stalling. |

**Table 2.**
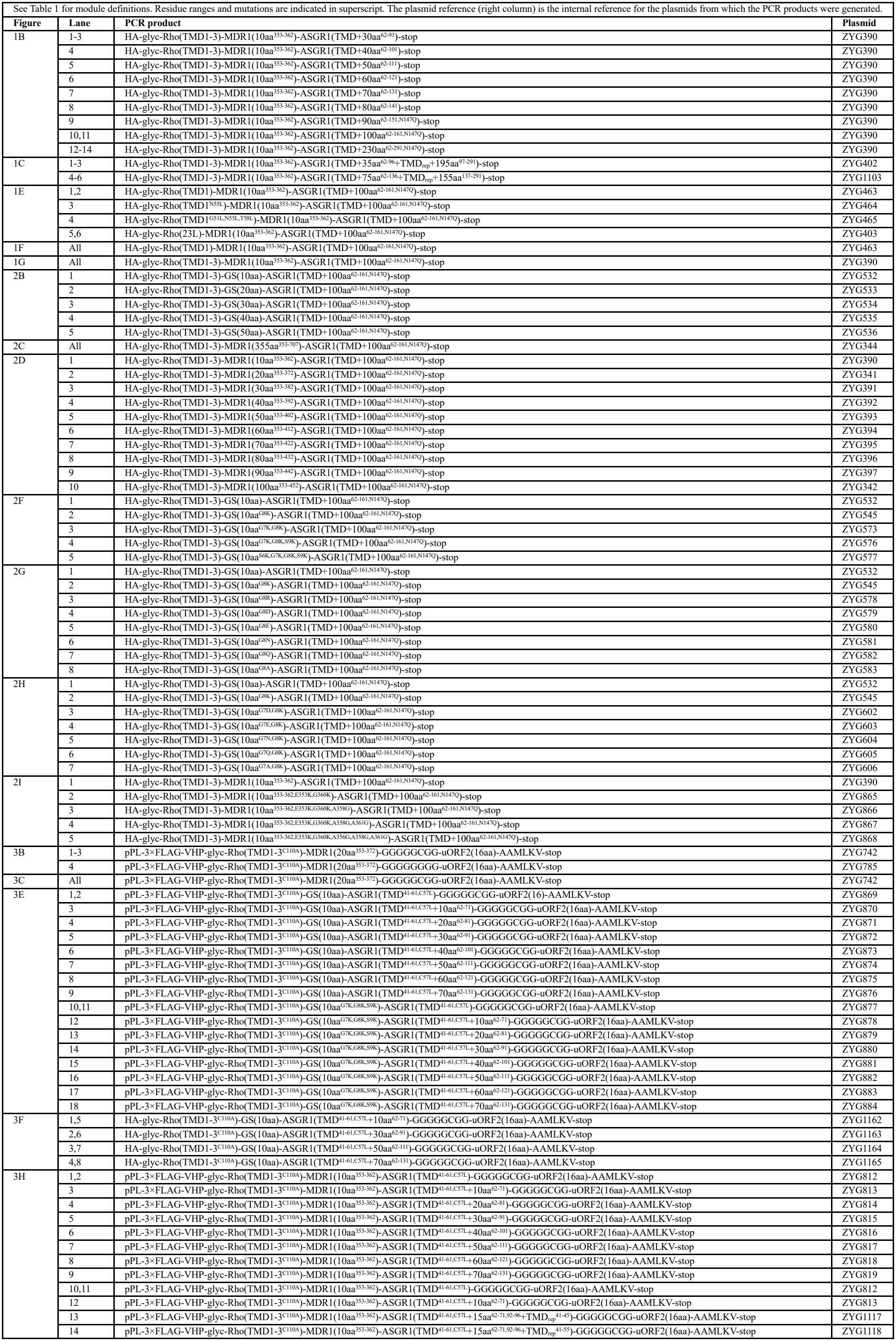
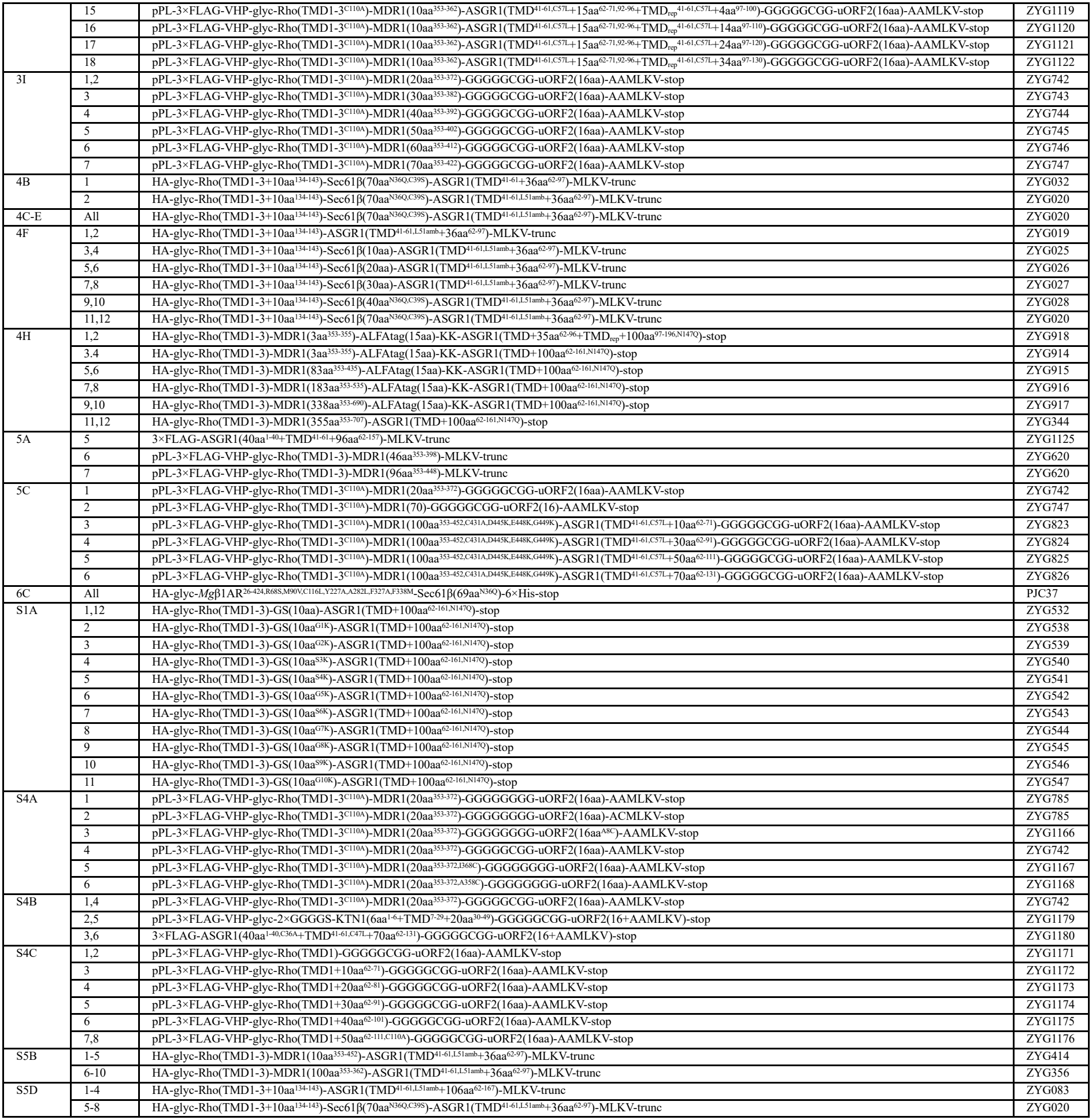
List of constructs used for in vitro translation.

Whereas a short tail (30 aa) was translocated efficiently as judged by C-tail glycosylation, long tails (≥60 aa) were hardly translocated, with a graded effect at intermediate lengths (Fig. 1B). To the extent a small amount of translocation was seen with a very long tail (230 aa), it was prevented by Apratoxin A (ApraA), a potent inhibitor of the Sec61 lateral gate^47,48^.

Translocation of the 30 aa tail was completely refractory to ApraA, presumably because it is inserted post-translationally by EMC^12^. Similarly, a short loop (35 aa) between two downstream TMDs was translocated efficiently in an ApraA-resistant reaction (Fig. 1C), presumably into the lipid cavity defined by the MPT^31^. However, a long loop (75 aa) in the same context almost entirely failed translocation. These results indicate that in the context of an MPT-engaged multipass membrane protein, a TMD can mediate efficient translocation of a short downstream domain via a Sec61-independent route, but cannot necessarily access Sec61 for translocation of a long downstream domain.

This behaviour differs from non-MPT contexts. For example, the ASGR1 TMD in its native single-pass context effectively engages Sec61 and translocates its long downstream domain with high efficiency^45,46^. Furthermore, a TMD preceded by a single artificial TMD composed of 23 leucine residues can mediate translocation of both short and long domains with similar efficiency, albeit by different routes: the short domain is translocated via a Sec61-independent route while the long domain uses a Sec61-dependent mechanism^12^. Thus, access to Sec61 within a multipass protein is not simply a matter of having a suitably hydrophobic Sec61-compatible TMD, but depends on other contextual variables.

### The MPT inhibits Sec61-mediated insertion of internal TMDs

The simplest explanation for the inability of an internal TMD to access Sec61 is prevention by one or more MPT factors. BOS binds at the hinge region that moves upon Sec61 opening^26,40^, potentially impeding this key conformational change; PAT and GEL can bind substrate to potentially restrict its mobility and access to Sec61^26,31,39^; PAT can wedge between the ribosome and Sec61 to sterically block Sec61 opening^26,43^. To test the role of the MPT in impeding Sec61 access by internal TMDs, we reduced its recruitment to the Sec61 channel by either manipulating the substrate or by knockout of individual MPT factors.

Similar to Rho(TMD1-3), a simpler construct containing only Rho(TMD1), which initiates MPT assembly at Sec61^26^, also prevented downstream long-domain translocation by the next TMD (Fig. 1D, 1E). Decreasing the hydrophilicity of Rho(TMD1) with one or three leucine substitutions, which reduces MPT recruitment^26^, increased the efficiency of downstream long-domain translocation (Fig. 1E). A similar effect was seen when Rho(TMD1) was replaced with an artificial TMD composed of 23 leucine residues (23L). Thus, a TMD’s capacity to mediate downstream long-domain translocation correlates inversely with whether the preceding TMD(s) have triggered MPT assembly behind Sec61.

Consistent with this finding, we found that the normally inefficient TMD-mediated long-domain translocation downstream of Rho(TMD1) or Rho(TMD1-3) could be improved by knocking out the PAT complex and improved even more by also knocking out GEL and BOS (Fig. 1F, 1G). This long-domain translocation was inhibited by ApraA, indicating that its translocation was via Sec61. Thus, substrate-driven assembly of the MPT behind Sec61 impairs nascent TMD access to Sec61’s lateral gate, thereby precluding efficient long-domain translocation. This inhibition seems to be multi-factorial and may involve contributions from PAT, GEL, and BOS, potentially by the mechanisms noted above.

### Loop length, flanking charge, and structure influence TMD access to Sec61

Many multipass proteins contain internal non-cytosolic domains that translocate through Sec61 (i.e., are inhibited by ApraA), suggesting that there must be mechanisms to overcome MPT inhibition of Sec61. To define these mechanisms, we systematically varied different properties of our model Rho(TMD1-3)-ASGR1 substrate and monitored translocation of a long (100 aa) downstream domain (Fig. 2A). As described in turn below, we found that inter-TMD cytosolic loop length, TMD-flanking charge, and TMD-flanking secondary structure each contribute to the ability of an internal TMD to overcome MPT inhibition.

**Figure 2.**
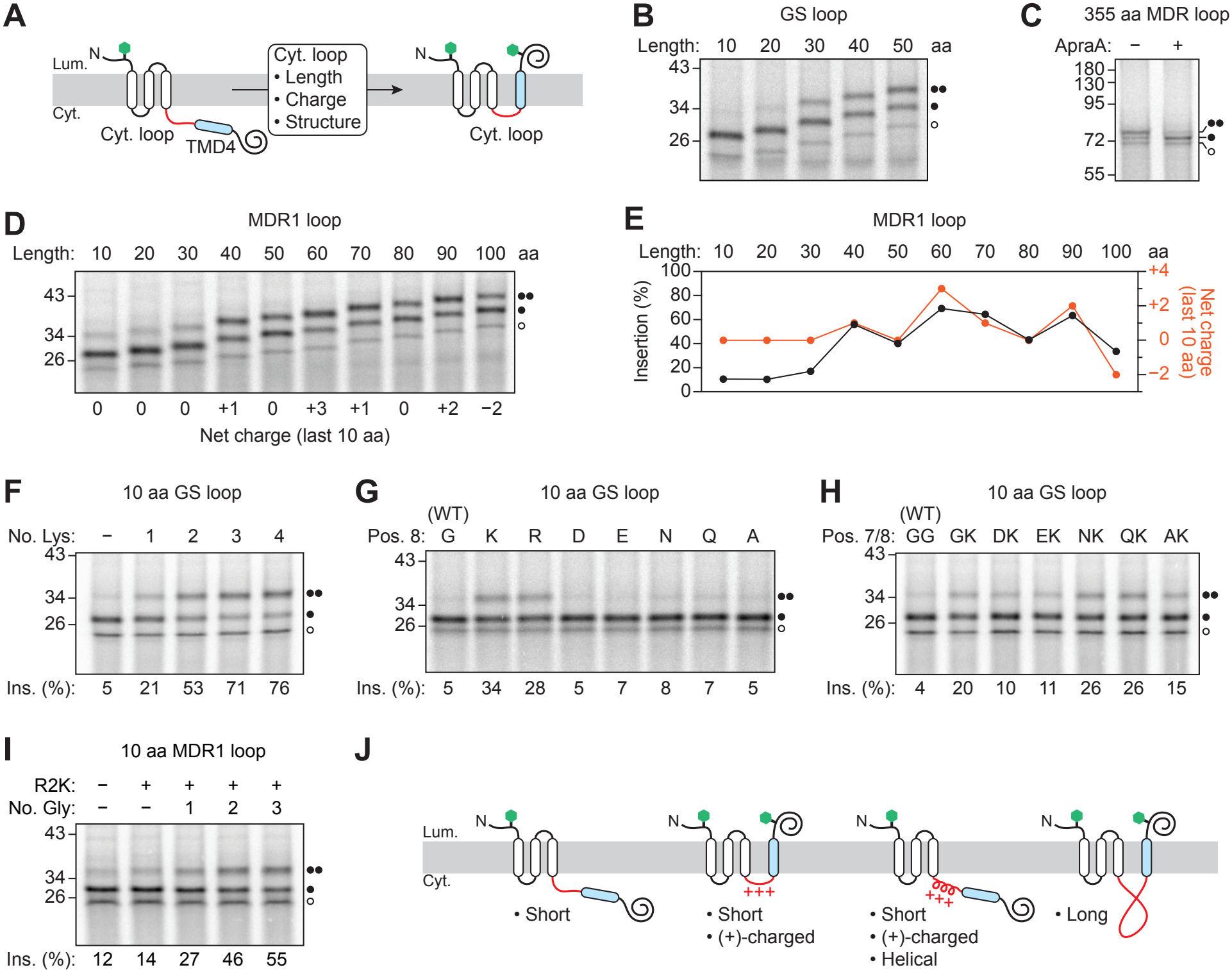
Features of the upstream cytosolic loop affect downstream TMD insertion. A, The indicated Rho(TMD1-3)-based construct was used to test how features of the cytosolic (cyt.) loop (red) preceding TMD4, including length, charge and structure, affect downstream TMD4 insertion. A long (100 aa) tail was included downstream of TMD4. B-D, Insertion of Rho(TMD1-3)-based constructs containing the following cytosolic loops preceding TMD4: Gly-Ser (GS) linkers of increasing lengths (B), the 355 aa cytosolic domain of MDR1 (C), and fragments of the cytosolic domain of MDR1 of increasing lengths (D). Crude ER membranes in total translation reactions were analysed. Insertion of TMD4 is monitored by glycosylation of the downstream tail (indicated by two filled circles). E, The percentage insertion (ins.) of TMD4 in D is plotted (black) alongside the net charge of the 10 aa preceding TMD4 (orange). There is a close correlation between insertion and net charge in the cytosolic loop immediately preceding TMD4. F-H, Insertion of Rho(TMD1-3) constructs containing variations of the 10 aa cytosolic GS loop preceding TMD4. Properties tested included the number of positively charged lysine residues (F), residues with different charge and polarity (G), and combinations of charge and polarity (H). For F, the modified residues spanned positions 6-9 of the 10 aa GS loop, while for G and H, the modified residues were in position (pos.) 8 or positions 7 and 8, respectively. The effect of the position of the positive charge on TMD4 insertion was tested in Fig. S1. See Tables 1 and 2 for construct details. Pelleted SPCs were analysed for F and H, while crude ER membranes in total translation reactions were analysed for G. Percentage insertion (ins.) of TMD4 is indicated below the gel. I, Insertion of Rho(TMD1-3) constructs containing the 10 aa cytosolic MDR1 loop preceding TMD4. A net +3 charge (one arginine and two lysines, abbreviated as R2K) was added, as well as an increasing number of glycine residues to break the helical structure of the loop (see Fig. S2). Crude ER membranes in total translation reactions were analysed. Percentage insertion (ins.) of the TMD4 is indicated below the gel. J, Summary of cytosolic loop properties and their effect on downstream TMD insertion.

In the first experiment, we separated the ASGR1 TMD from Rho(TMD1-3) with a flexible glycine-serine (GS) linker of various lengths. Although very little translocation was seen with GS linkers of 10 or 20 aa, a progressive increase was seen from 30 to 50 aa (Fig. 2B). A similar effect was seen for segments of polypeptide taken from the native large cytosolic domain from the multipass protein MDR1, with efficient downstream long-domain translocation seen with the entire 355 aa loop (Fig. 2C, 2D). This translocation was ApraA-inhibited, and hence Sec61-dependent (Fig. 2C).

Inspection of translocation efficiencies across the different MDR1 loop lengths revealed variability that could not be attributed to loop length alone (Fig. 2E). Correlating this variation with the MDR1 loop sequence showed that positive net charge in the 10 aa preceding the ASGR1 TMD improved downstream long-domain translocation. This correlation was validated by introducing lysine residues into the 10 aa GS linker, showing a progressive stimulation of downstream long-domain translocation from 0 to 4 positive charges (Fig. 2F). A moderate position effect was seen with maximal stimulation 3 or 4 residues preceding the TMD (Fig. S1). Lysine and arginine were similarly effective, with an adjacent negative charge partially offsetting the effect of a positive charge (Fig. 2G, 2H). Consistent with these results, internal TMDs of human multipass proteins that mediate downstream long-domain translocation have an average cytosolic flanking charge of +1.95, the long-observed positive-inside rule^1,3^.

Surprisingly, however, adding a net +3 charge to the 10 aa MDR1 linker was ineffective at stimulating the ensuing TMD’s translocation activity (Fig. 2I). As this short domain is predicted to form an alpha helix (Fig. S2), we introduced glycine residues at multiple positions and found a progressive increase in downstream TMD-mediated translocation (Fig. 2I). Taken together, the findings highlight flanking positive charge as a key determinant of a TMD’s capacity to overcome MPT-inhibition of Sec61 (Fig. 2J). Local helical structure can inhibit the effect of positive charge, whereas a long unstructured linker can bypass (at least partially) the need for flanking positive charge. Thus, multiple additional parameters beyond TMD hydrophobicity determine whether an internal TMD has access to Sec61 for downstream long-domain translocation.

### A crosslinking assay to monitor Sec61 inhibition by the MPT

To understand how Sec61 access by an internal TMD is controlled, we developed a crosslinking assay to monitor the position of CCDC47’s latch helices as a proxy for MPT inhibition of Sec61. M475 at the tip of the latch helices of CCDC47 (Fig. 3A) was replaced by cysteine, verified to assemble into the PAT complex, and verified to retain function (Fig. S3). Semi-permeabilised cells (SPCs) prepared from CCDC47 knockout cells re-expressing CCDC47(M475C) were used for in vitro translocation and crosslinking assays with the aim of monitoring substrate-triggered changes in the position of CCDC47’s latch helices.

**Figure 3.**
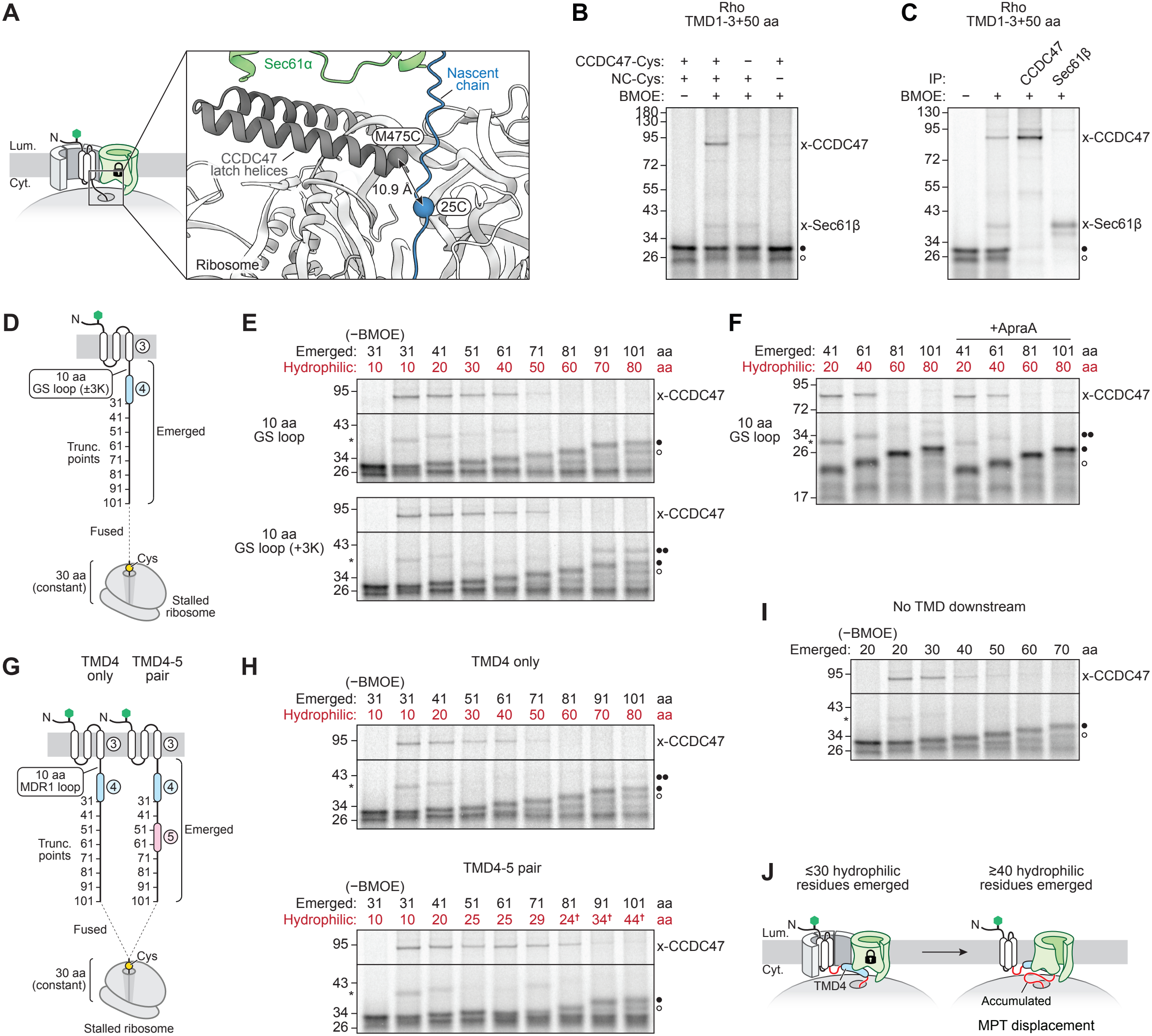
Cytosolic polypeptide accumulation displaces the MPT. A, Structure of the ribosome-MPT junction (PDB 7TUT) showing the close proximity between the emerging nascent chain (blue) and the latch helices of CCDC47 (grey). The Cα atoms of CCDC47 M475 and the nascent chain residue positioned 25 aa from the peptidyl transferase centre (PTC) are shown as spheres. For CCDC47 crosslinking experiments, M475 of CCDC47 was mutated to cysteine (M475C), and a cysteine residue was introduced into the nascent chain (NC) at position 25 aa from the PTC (25C). In the presence of CCDC47, the close proximity between the two cysteine residues enables crosslinking by the thiol-reactive crosslinker BMOE. B, Rho(TMD1-3) constructs were translated in RRL in the presence of SPCs containing CCDC47 M475C and stalled 50 aa downstream of TMD3 using eRF1-AAQ (see Methods). The 50-aa downstream segment consisted of 20 aa MDR1 loop followed by a 30 aa constant region that was used for all CCDC47 crosslinking experiments to maintain a consistent local sequence around the cysteine at the exit tunnel mouth (25 aa from the PTC). Pelleted SPCs were crosslinked with BMOE, and the resulting samples were analysed by SDS-PAGE and autoradiography. Control reactions used CCDC47 without cysteine at position 475, a nascent chain (NC) lacking cysteine, or omission of BMOE. C, The two major crosslinks seen in B were confirmed to be CCDC47 and Sec61β by denaturing IP using anti-CCDC47 and anti-Sec61β antibodies. D-I, CCDC47 crosslinking experiments were performed as in B, but using constructs stalled at various lengths downstream of TMD3. Downstream segments comprised either the uncharged or charged (3K) 10 aa GS loop followed by TMD4 (D-F), the 10 aa cytosolic MDR1 loop followed by either TMD4 or a TMD4-TMD5 pair separated by a 15 aa inter-TMD loop (G, H), or the MDR1 loop alone (I). The diagram in D corresponds to gels in E and F, while the diagram in G correspond to gels in H. The chain length between the end of TMD3 and the ribosome exit site was defined as the ‘emerged’ length and was followed by the 30 aa constant segment that is mostly contained within the ribosome exit tunnel. Both the total number of emerged residues and the number of emerged hydrophilic residues (red; calculated by subtracting the TMD lengths from the total emerged length) are indicated above the gels. The daggers (^†^) indicate further subtraction of the 15 aa loop between TMD4 and TMD5 from the hydrophilic-residue count, because at these lengths the TMD4-5 pair is predicted to have inserted into the membrane, causing the inter-TMD loop to vacate the ribosome-MPT junction. Where indicated, 2 µM ApraA was included during translation. Asterisk indicates Sec61β crosslink. J, Diagram illustrating the displacement of the MPT, as monitored by CCDC47 crosslinking, as the length of non-translocated polypeptide accumulates at the ribosome-MPT junction.

We found that Rho(TMD1-3) ribosome-nascent-chain complexes (RNCs) stalled 50 aa downstream of TMD3 (with the final ∼30 aa inside the ribosome) could be crosslinked to CCDC47(M475C) when the nascent chain contained a cysteine at the mouth of the ribosome exit tunnel, 25 aa from the peptidyl transferase centre (PTC) (Fig. 3B). The CCDC47 crosslink, which was verified by immunoprecipitation (Fig. 3C), was dependent on both M475C and the nascent chain cysteine. The nascent chain cysteine also crosslinked to a single endogenous cysteine in the cytosolic domain of Sec61β. Although this is consistent with the predicted location of Sec61β’s cytosolic domain, its flexibility and unclear function made this crosslink difficult to interpret. We therefore focused on the precisely positioned crosslink to CCDC47(M475C).

As expected, the CCDC47 crosslink was dependent on the nascent chain cysteine being near the mouth of the exit tunnel where M475 resides in an assembled MPT, and was enhanced for substrates that recruit the MPT to Sec61 (Fig. S4A-C). Thus, the crosslink provides a highly specific readout of whether CCDC47’s latch helices are in their Sec61-inhibiting position for any RNC of interest. This assay therefore allows us to monitor the position of CCDC47’s latch helices for the RNCs of several Rho(TMD1-3) variants that we had characterised above, provided that each RNC contains a single cysteine 25 aa from the PTC at the mouth of the exit tunnel.

### Sec61 engagement is not required to relieve its inhibition by the MPT

We first analysed two matched situations where TMD4 emerges 10 aa downstream of Rho(TMD1-3): a context in which TMD4 does not engage Sec61 (i.e., preceded by a simple 10 aa GS linker) or a context where it does (i.e., 10 GS with 3 lysine residues). We had expected that displacement of CCDC47’s latch helices would correspond with Sec61 opening by TMD4. Surprisingly, however, the pattern of CCDC47 crosslinking was essentially identical for these two constructs (Fig. 3D, 3E). In both cases, CCDC47 was at the exit tunnel when TMD4 first emerged from the ribosome (i.e., when a total of 31 aa had emerged downstream of TMD3), remained at this position until an additional 30 aa had emerged from the ribosome, then dissociated substantially when another 10 aa emerged.

Elongation by an additional 20 aa (corresponding to 60 emerged aa downstream of TMD4, 91 aa downstream of TMD3) led to glycosylation of the C-terminal soluble domain for the construct with flanking positive charges, but not for the construct with the uncharged GS loop, thereby confirming their difference in Sec61 engagement and translocation. These results suggest that Sec61 engagement is not required for CCDC47 dissociation, which occurs even when the cytosolic loop preceding TMD4 is suboptimal. Indeed, similar CCDC47 displacement was also seen in the presence of ApraA (Fig. 3F). Thus, the timing of CCDC47 displacement downstream of TMD4 is not impacted by whether TMD4 initiates translocation through Sec61 or not.

Instead, the findings suggest that CCDC47 dissociates from its position in a polypeptide length-dependent manner. The interval when CCDC47 dissociation is most obvious corresponds to a length when 61-71 aa has accumulated between TMD3 in the membrane and the ribosome surface: a 10 aa cytosolic loop, TMD4 (21 aa), and another downstream 30-40 aa. This length is noteworthy because it is just long enough to allow TMD4 to engage Sec61’s lateral gate in a looped configuration and initiate downstream translocation. Importantly, MPT-mediated translocation decreases noticeably between a 30 aa loop and a 40 aa loop (Fig. 1B). Thus, CCDC47 dissociation occurs at a point when the MPT is becoming a less suitable route for insertion, giving the substrate an opportunity to engage Sec61. This key change in translocon organisation occurs before Sec61 engagement, which is not a pre-requisite for CCDC47 dissociation.

### Non-translocated polypeptide triggers access to Sec61

One interpretation of the observed nascent chain length-dependent CCDC47 displacement is that accumulation of non-translocated polypeptide in the confined space of the ribosome-MPT junction is the key trigger. In this view, the rising entropic cost and ensuing force of confining an elongating unstructured polypeptide are alleviated by displacing part or all of the MPT to create more space. This idea was supported by two additional findings. First, placing a fifth TMD (TMD5) 15 aa downstream of TMD4 delayed CCDC47 displacement by ∼20 aa relative to the situation with TMD4 alone (Fig. 3G, 3H). Second, having no TMDs in the soluble domain downstream of Rho(TMD1-3) triggered CCDC47 displacement ∼20-30 aa earlier than the construct with TMD4 (Fig. 3I). Thus, the timing of CCDC47 displacement downstream of TMD3 occurs at successively later points when the sequence contains 0, 1, or 2 TMDs, with each adding a ∼20-30 aa delay.

From these analyses, we conclude that accumulation of non-translocated hydrophilic polypeptide at the ribosome-MPT junction is a key trigger of CCDC47 displacement from its Sec61-inhibiting position (Fig. 3J). The rough estimate for the volume of the ribosome-MPT junction is ∼43,000 Å^3^, with about 70% of this abutting the MPT-circumscribed lipid cavity and the remainder in the Sec61 cytosolic vestibule (Fig. S4D). The MPT-adjacent cavity can accommodate ∼30-40 aa of unstructured polypeptide, depending on its composition and which regions of this space can be accessed (see Methods). This matches the point at which CCDC47 is displaced when the sequence downstream of TMD3 has no other TMDs (Fig. 3I). The delay in CCDC47 displacement by TMDs in the downstream sequence (Fig. 3G, 3H) suggests that they do not contribute to filling the aqueous ribosome-MPT junction, presumably because TMDs partition into the interfacial region of the membrane^29,49^. Hence, when one TMD is present 10 aa downstream of TMD3, up to ∼30 aa of hydrophilic polypeptide can emerge after TMD4 into an intact junction. When two TMDs are present with preceding linkers of 10 and 15 aa, CCDC47 remains in place until more than ∼20 aa emerges downstream of TMD5.

Importantly, the TMD4-TMD5 unit would insert into the membrane behind Sec61 shortly after TMD5 fully emerges^31^, thereby vacating any space they might have taken in the ribosome-MPT junction. Thus, as long as closely-spaced TMDs continue to emerge from the ribosome, CCDC47 would remain in place, allowing Sec61-independent pairwise TMD insertion via the MPT. This matches results from selective ribosome profiling, which suggests that the MPT remains associated with the ribosome during insertion of multipass membrane proteins containing only short inter-TMD loops^42,44^. Our findings show that interruption of this orderly succession of pairwise TMD insertion by a soluble domain >30 aa displaces CCDC47’s latch helices from their Sec61-inhibiting position.

A long soluble domain that follows an internal N_cyt_ TMD of a multipass protein triggers CCDC47 displacement at precisely the length when the TMD can insert into Sec61’s lateral gate in a looped configuration. Relative to most TMDs in multipass proteins, TMDs that precede long translocated loops are substantially more hydrophobic and are flanked by an unstructured loop with an average net +1.95 flanking charge, making them good Sec61 substrates^1^. Once Sec61 is engaged, the MPT factors cannot bind to their positions behind Sec61, allowing OST recruitment for potential glycosylation of long loops^42–44^. Thus, through entropic displacement, a long luminal domain in the middle of a multipass protein triggers access to Sec61 of the preceding TMD at exactly the correct time for its productive engagement with Sec61’s lateral gate. Of the 2,297 human multipass proteins with 4 or more TMDs, 845 of them contain at least one ≥30 aa translocated loop somewhere beyond TMD2 that would potentially trigger MPT-to-Sec61 translocon switching.

The timing of CCDC47 displacement is a direct consequence of the architecture of the ribosome-MPT junction and the constrained space available for the accumulation of non-translocated hydrophilic polypeptide. It is important to note that there is not a sharp length cutoff, but more of a progressive loss with an upper limit. This is consistent with an entropic mechanism in which the penalty increases progressively with chain length, but with a hard limit based on the overall available space. Furthermore, it seems likely that amino acid composition and propensity for local structure formation of the accumulating nascent chain would also influence the length at which CCDC47 is displaced. Notwithstanding these variables, the approximate polypeptide length at which displacement occurs, ∼30-40 aa, matches the approximate volume of the ribosome-MPT junction.

### Long cytosolic loops trigger ribosome detachment

Our analysis of long extracellular loop translocation also revealed that long cytosolic loops similarly displace CCDC47 after >30-40 aa emerge into the ribosome-MPT junction (Fig. 3I). This observation presumably explains why lengthening the GS-linker loop preceding TMD4 facilitated downstream translocation (Fig. 2B): the MPT is displaced by the time TMD4 emerges from the ribosome, allowing TMD4 to engage Sec61. Displacement is presumably needed to accommodate the synthesis of cytosolic domains, many of which are large and folded, that cannot otherwise fit within the relatively confined ribosome-MPT junction. To understand how a TMD that follows a long cytosolic loop re-initiates membrane insertion after the MPT has been re-organised (as judged by displacement of CCDC47 latch helices), we monitored the TMD’s interactions using site-specific photocrosslinking.

We assembled RNCs comprising Rho(TMD1-3) followed by a long soluble segment and TMD4, stalled just after TMD4 had emerged from the ribosome (Fig. 4A). Amber suppression was used to install the UV-activatable photo-crosslinker p-benzoyl-L-phenylalanine (Bpa) in TMD4. Irradiation of this membrane-inserted RNC produced a single UV- and amber-dependent crosslink to a ∼50-60 kDa protein (Fig. 4B, 4C) that co-migrated through a sucrose gradient with ribosomes and the singly-glycosylated nascent chain (Fig. 4D). Minor ribosome-free populations of a smaller product that failed amber suppression and a larger product that prematurely released from the tRNA (and hence, was glycosylated at a C-terminal site) were also observed. Thus, the primary interaction partner of a nascent TMD4 of this membrane-inserted population of RNCs is a protein of ∼50-60 kDa.

**Figure 4.**
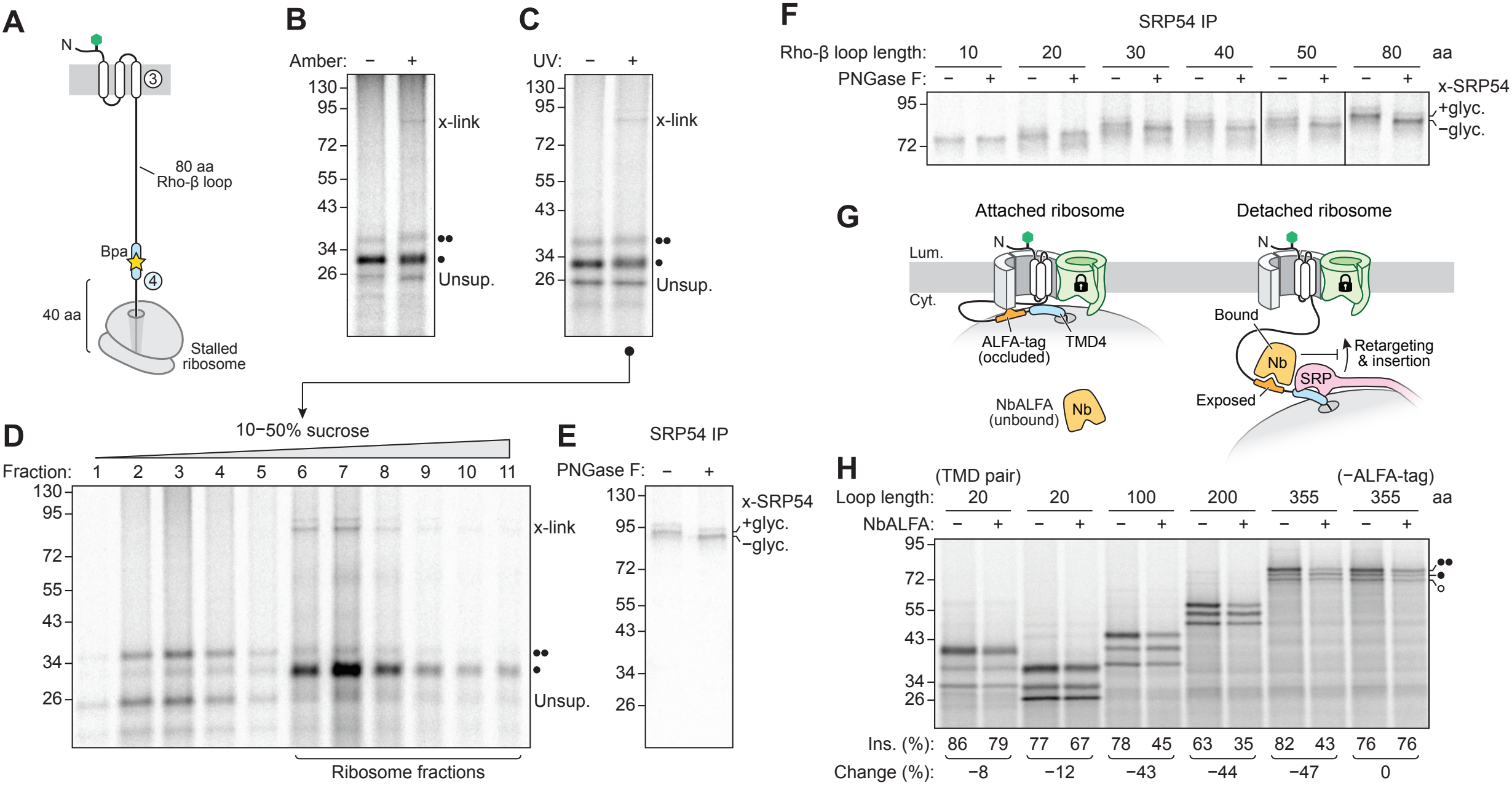
Long cytosolic loops trigger ribosome detachment and retargeting. A, Diagram depicting the Rho(TMD1-3) construct used for site-specific photo-crosslinking. In these experiments, the cytosolic loop preceding TMD4 was an 80 aa loop consisting of a fusion between the 10 aa of Rho downstream of TMD3 and the first 70 aa of Sec61β (abbreviated as Rho-β). Similar results were seen when the 100 aa cytosolic MDR1 loop was used instead (see Fig. S5A, S5B). An amber codon was introduced at L51 of the ASGR1 TMD (TMD4; L51amb) to enable Bpa incorporation by amber suppression during translation (shown as a yellow star). B,C, Rho(TMD1-3) constructs with or without L51amb in TMD4 were translated in RRL in the presence of crude ER membranes and stalled 40 aa downstream of TMD4 using truncated mRNAs. Pelleted membranes were irradiated under a UV lamp, then analysed by SDS-PAGE and autoradiography. A major crosslinking product could be seen, which was both amber dependent (B) and UV dependent (C). The faster migrating band (labelled unsup.) represents nascent chain that had failed amber suppression. D, Samples from C were separated by centrifugation on a 10-50% sucrose gradient. The major crosslink co-migrated with the singly glycosylated nascent chain in the ribosome-associated fractions. E, Denaturing IP using anti-SRP54 antibodies was performed using samples from a photo-crosslinking experiment identical to B and C, confirming the identity of the major crosslink as SRP54. The size shift following PNGase F treatment indicates that SRP54 is crosslinked to the glycosylated and hence membrane-inserted nascent chain. F, As in E, but with constructs containing shorter cytosolic Rho-β loops. Crosslinking of SRP54 to the inserted nascent chain population was only seen for constructs containing the longer Rho-β loops. G, Diagram illustrating the ALFA-tag experiment to test ribosome detachment and retargeting during translation of Rho(TMD1-3) constructs containing long cytosolic loops. Constructs contain an ALFA-tag in the cytosolic loop just preceding TMD4, and a long (100 aa) downstream translocated tail. Translations are performed in the presence of NbALFA. If the ribosome remains attached to the membrane, the ALFA-tag would be occluded and TMD4 insertion would proceed normally through Sec61 (left). If the ribosome detaches from the membrane, the added NbALFA would bind to the exposed ALFA-tag and impair ribosome retargeting and insertion of the TMD4 (right). H, ALFA-tag experiment as described in G. The cytosolic loop preceding TMD4 consisted of fragments of the MDR1 loop fused to an ALFA-tag, and the total length of the cytosolic loop is indicated. Translations were performed with or without 20 µM NbALFA. For the ‘TMD pair’ construct, TMD5 was added 35 aa downstream of TMD4 to form a pair whose insertion is likely to proceed in a Sec61-independent manner (see Fig. 1C). Crude ER membranes in total translation reactions were analysed. Percentage insertion (ins.) and percentage change in insertion of TMD4 in the presence of NbALFA are indicated below the gel. See Methods and Tables 1 and 2 for construct details.

Surprisingly, denaturing immunoprecipitation identified this crosslinking partner as SRP54 (Fig. 4E). The SRP54 crosslink shifted by ∼4 kDa after treatment with PNGase F, indicating that it represents an interaction between SRP54 and the singly-glycosylated (and hence, membrane inserted) Rho(TMD1-3) RNC. Varying the loop length between Rho(TMD1-3) and TMD4 showed that although loops shorter than 30 aa also produced SRP54 crosslinks, these were not glycosylated and evidently represented off-pathway products that had failed correct membrane insertion of Rho(TMD1-3). SRP54 crosslinks to glycosylated RNCs began at a loop length of 30 aa and were seen for all longer lengths (Fig. 4F).

Because the binding sites of SRP54 and Sec61 are mutually exclusive, these results lead to the surprising conclusion that the ribosome detaches from the MPT-Sec61 complex during the synthesis of long cytosolic loops. A similar conclusion was recently reached on the basis of selective ribosome profiling studies in yeast^50^. Our biochemical experiments complement this work and show that as hydrophilic polypeptide accumulates at the ribosome-MPT junction, the entropic force imposed by a tethered unstructured domain displaces the latch helices of CCDC47 and detaches the ribosome. Of the 2,297 human multipass proteins with 4 or more TMDs, 1,001 contain cytosolic loops ≥30 aa. At the resolution of our assays, both events seem to occur roughly concurrently: at ∼40 aa of hydrophilic polypeptide accumulation. They either occur in close succession or ribosome detachment is the only event, which necessarily leads to the loss of CCDC47 crosslinks observed above.

### A detached ribosome requires re-targeting to complete membrane insertion

After detachment, at least two obstacles probably preclude ribosome re-binding despite the ribosome remaining tethered to the membrane: re-binding may be impeded by a dynamic and flexible nascent chain, and highly abundant cytosolic ribosome-binding proteins such as NAC may block the Sec61 docking site^51,52^. To overcome these barriers and re-engage the translocation machinery, the ribosome may need to use the SRP pathway^53,54^, explaining the crosslinking to TMD4. We therefore tested whether detachment and re-targeting indeed occur during the co-translational membrane protein biogenesis, and whether such events are functionally important for translocation. To do so, we devised a strategy to trap a detached RNC and sterically block the re-targeting step.

We inserted an ALFA-tag^55^, followed by two lysine residues, just preceding TMD4 and monitored downstream domain translocation in the presence or absence of an ALFA nanobody. If TMD4 emerges from a membrane-bound ribosome and directly engages Sec61 at the first opportunity (that is, immediately upon MPT displacement), insertion of TMD4 would occur normally even in the presence of nanobody. By contrast, detachment prior to TMD4 emergence would expose the ALFA-tag to the cytosol for an appreciable period of time before re-targeting, allowing the nanobody to bind and sterically impede this process. As expected, the nanobody had very little impact on Sec61-mediated TMD4 insertion for a construct where the loop between TMD3 and TMD4 was 20 aa (Fig. 4H). This is evident from a largely unchanged ratio of doubly-glycosylated product (indicative of TMD4 insertion) to singly-glycosylated product (indicative of TMD4 failure). The same was seen for a 20 aa loop followed by a TMD pair that inserts via a Sec61-independent route.

By contrast, TMD4 preceded by a longer cytosolic loop was clearly impeded in its insertion by about 40-50% (Fig. 4H). This inhibition was dependent on both the ALFA-tag and the ALFA nanobody, as illustrated with the full cytosolic ATPase domain from MDR1. Thus, the TMD-proximal region becomes exposed to the nanobody for longer loops, consistent with ribosome detachment, and nanobody binding impairs re-targeting for subsequent insertion. Based on the crosslinking results and the known binding preferences of SRP54, we conclude that this re-targeting almost certainly involves the SRP pathway even though we could not experimentally perturb SRP-mediated retargeting without also disrupting the initial targeting event.

### The MPT can remain intact during ribosome detachment

To understand what happens to MPT components during ribosome detachment, we analysed affinity purified RNCs at a point just before and just after detachment. As expected from earlier biochemical and structural analysis^26^, Sec61 and each of the MPT complexes (PAT, GEL, BOS) were enriched with Rho(TMD1-3) RNCs stalled 50 aa downstream of TMD3 (Fig. 5A). By contrast, RNCs of the single-pass protein ASGR1 recovered fewer MPT complexes relative to the amounts of ribosomes and Sec61 recovered. Surprisingly, no diminishment of MPT recovery was seen with RNCs of Rho(TMD1-3) well beyond the point of detachment. Re-targeting was avoided in this experiment by omitting TMD4. Thus, although PAT, GEL, BOS and Sec61 do not interact with each other in isolation^41^, a 3-TMD insertion intermediate is evidently sufficient to both nucleate the MPT at the ribosome and stabilise it upon ribosome detachment.

**Figure 5.**
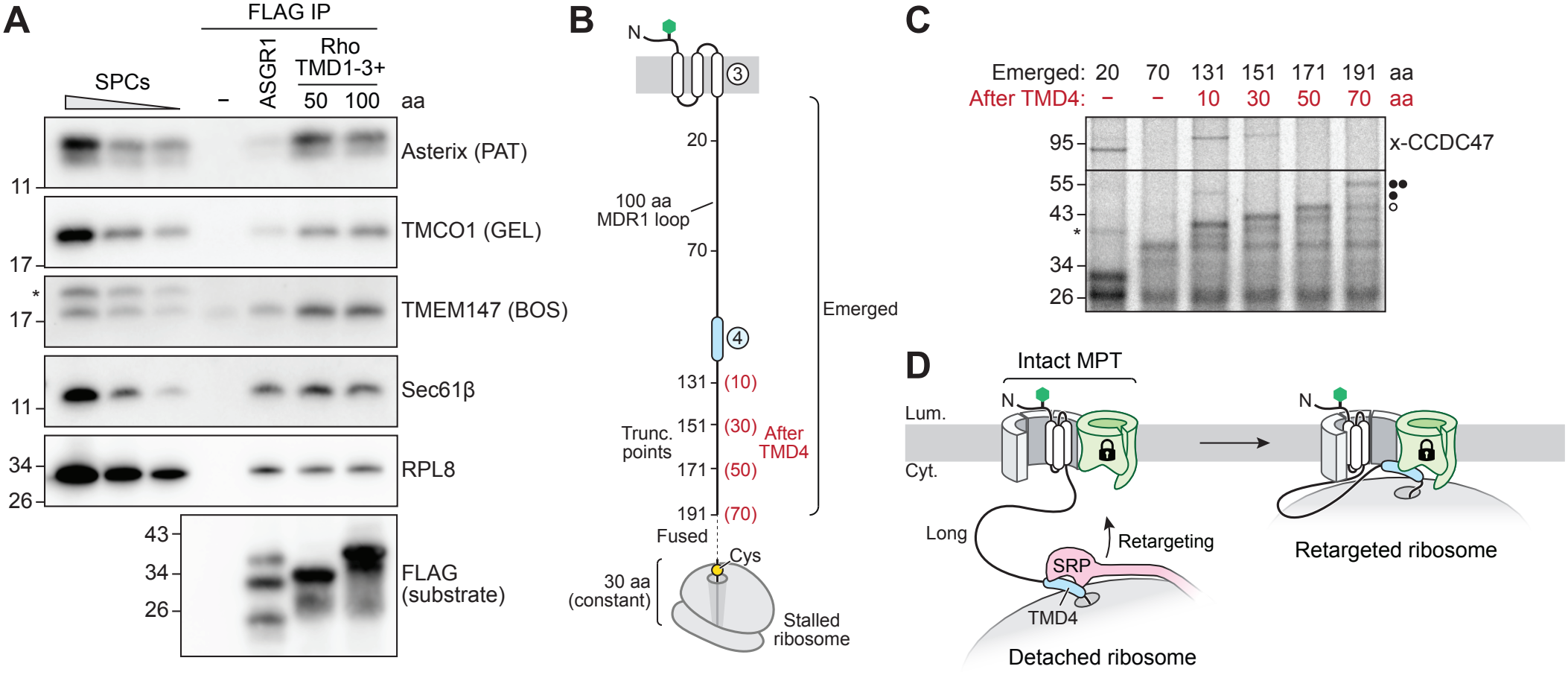
Detached ribosomes retarget to an intact MPT. A, N-terminal 3×FLAG tagged Rho(TMD1-3) constructs were translated in RRL in the presence of SPCs and stalled 50 or 100 aa downstream of TMD3 using truncated mRNAs. The downstream segment was the cytosolic MDR1 loop. As a control, a 3×FLAG-ASGR1 construct was stalled 100 aa downstream of its TMD and should not recruit the MPT. Pelleted SPCs were solubilised in 1% digitonin and subjected to IP using FLAG antibodies. Eluate samples were analysed by western blotting for various translocon components alongside a two-fold dilution series of SPCs. The amount of ASGR1 eluate loaded was adjusted so that the ribosome content roughly matched that of the Rho eluates. Asterisk indicates non-specific band. B, C. CCDC47 crosslinking experiment was performed as in Fig. 3 but using Rho(TMD1-3) constructs containing the 100 aa cytosolic MDR1 loop downstream of TMD3, followed by TMD4. A diagram is shown in B, and the corresponding gel is shown in C. Additional lysines were included at the C-terminus of the MDR1 loop to maximise downstream TMD4 insertion (see Methods). The number of emerged residues downstream of either TMD3 or TMD4 (red) are indicated above the gel. Asterisk indicates Sec61β crosslink. D, Diagram illustrating detachment of the ribosome during synthesis of a long cytosolic loop (left) and SRP-mediated retargeting of the ribosome back to the membrane (right). The MPT can remain intact during ribosome detachment.

Our site-specific crosslinking assay to CCDC47(M475C) verified that the ribosome exit tunnel was adjacent to CCDC47 (and Sec61β) before, but not after, ribosome detachment upon cytosolic loop synthesis (Fig. 5B, 5C). Elongation of this nascent chain to expose TMD4 outside the ribosome led to re-establishment of the CCDC47 (and Sec61β) crosslinks, indicating that the ribosome re-targeted to an intact MPT. Further elongation, which expels hydrophilic polypeptide into the ribosome-MPT junction, led to CCDC47 displacement, with eventual C-terminal domain translocation as seen by its glycosylation. It is presently unclear how the ribosome can re-establish its interaction with the MPT despite housing a long cytosolic loop that had earlier triggered its detachment. One explanation is that after detachment and re-attachment, most of the loop resides outside the MPT cavity via the gap between PAT and Sec61, which the polypeptide could not easily thread through at the earlier stage of elongation.

Although the MPT remained intact during our immunoprecipitation conditions for the Rho(TMD1-3) substrate, it might well dissociate upon ribosome detachment during biogenesis of most native substrates. The reason is that most long cytosolic loops occur between homologous duplicated TMD bundles. For example, the two 6-TMD bundles of ABC transporters or the four 6-TMD bundles of sodium and calcium channels are separated by long cytosolic loops. These self-contained bundles would be mostly folded, and might not nucleate the MPT as stably as our 3-TMD intermediate of a GPCR. This would explain why meta-analysis of ribosome profiling data shows that the MPT dissociates during synthesis of long cytosolic loops^41,44^.

It is also possible that the longer and harsher isolation procedures for profiling analysis lead to biochemical dissociation of ribosome-free MPT complexes, especially for mostly-folded bundles of TMDs. Notwithstanding these nuances, our findings show that a partially inserted multipass substrate can be retained (and protected) by an intact MPT during ribosome detachment and re-targeting, presumably to the same MPT, where insertion and folding can continue (Fig. 5D). Re-targeting to the same MPT avoids the need to find a vacant Sec61 and re-assemble a large multi-component machinery in the middle of making a multipass membrane protein.

### Pharmacologic rescue of membrane protein misfolding due to incorrect triage

Because many TMDs in multipass proteins are insufficiently hydrophobic to pass through Sec61’s lateral gate^1,34^, inappropriate triage to Sec61 would result in failed insertion, perhaps explaining why some multipass proteins are produced inefficiently. A strong prediction of this hypothesis is that Sec61 blockade with ApraA should actually improve biogenesis for at least some Sec61-independent multipass proteins (i.e., without any large translocated domains), in contrast to the marked impairment of multipass proteins with large translocated domains as shown earlier^26,31,47^. We tested this prediction in cells for several different classes and topologies of membrane proteins. Remarkably, ApraA modestly but clearly improved biogenesis for several proteins (Fig. 6A).

**Figure 6.**
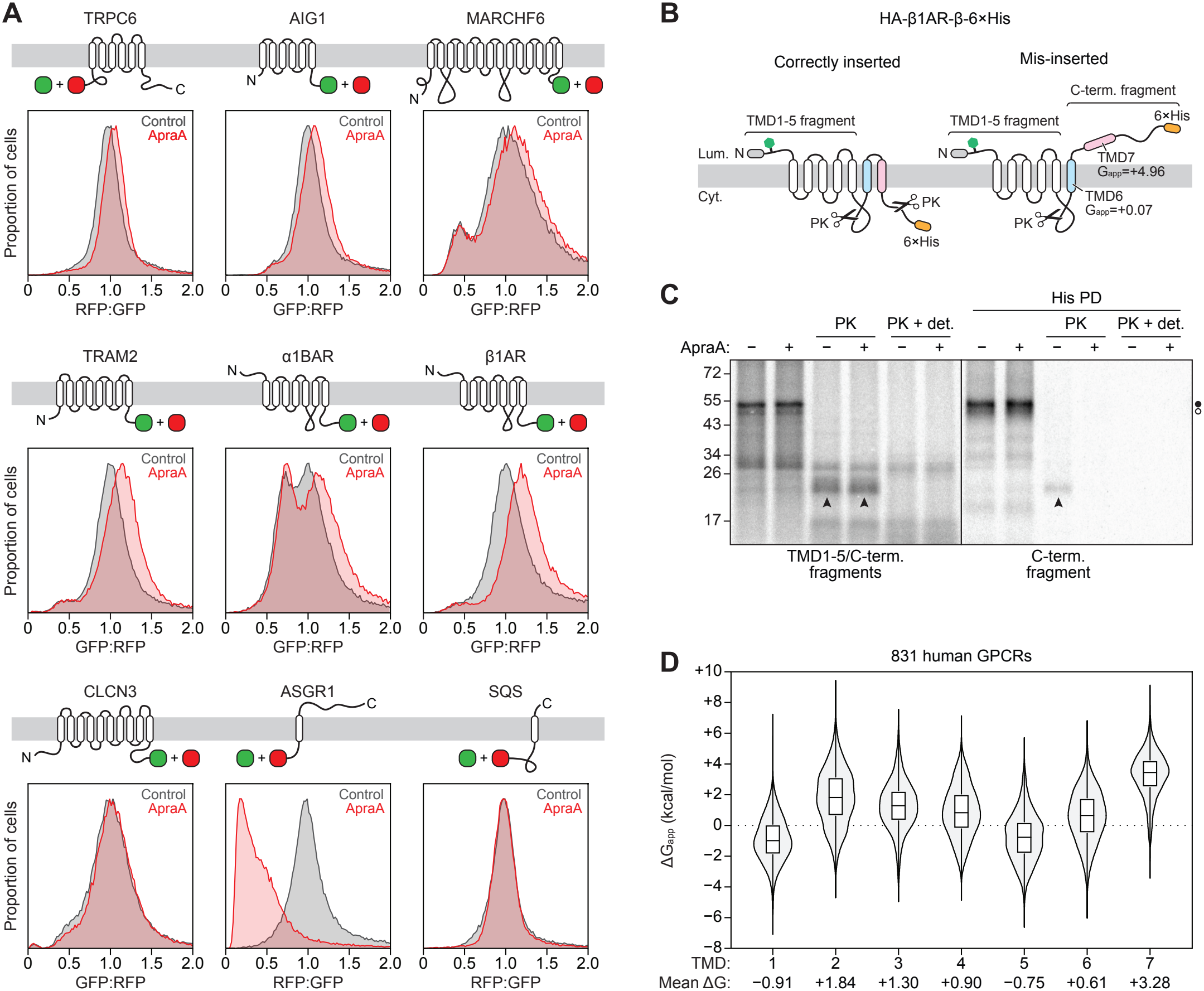
Inappropriate translocon switching results in failed insertion. A, Flow cytometry experiments analysing the stability of a panel of multipass membrane protein reporters in the presence of a Sec61 inhibitor. Each reporter construct was fused to either GFP or RFP, which is separated by a P2A skipping sequence from the reciprocal fluorescence protein (RFP or GFP, respectively). P2A-induced peptide bond skipping generates a standalone fluorescent protein that serves as an internal translational control (also see Fig. S3B). Expression of the reporters was induced for 6 h in combination with 200 nM ApraA and analysed by flow cytometry. Fluorescence intensities normalised to the translation control are shown as histograms. Most multipass proteins tested in this panel display modest stabilisation upon Sec61 inhibition. B, Diagram depicting mis-insertion of β1AR, which can be assayed by protease protection. A *Meleagris gallopavo* β1AR construct containing a disordered Sec61β segment followed by a 6×His tag at its C-terminus (HA-β1AR-β-6×His) was used for this experiment. TMD7 of β1AR, which forms TMD pair with TMD6, has a very high apparent free-energy difference for insertion (ΔG_app_). Consequently, inappropriate engagement of Sec61 by TMD6 may result in the complete translocation of TMD7 and its downstream C-terminal tail into the ER lumen. Digestion by Proteinase K (PK) enables detection of this mis-inserted species by generating a unique protected C-terminal fragment (TMD6 and onwards) that can be enriched using the 6×His tag. C, Protease protection assay as described in B. HA-β1AR-β-6×His was translated in RRL in the presence of crude ER membranes with or without 2 µM ApraA. Pelleted membranes were left untreated or treated with PK with or without 0.5% (v/v) of the detergent Triton X-100 (det.), as indicated. The protected C-terminal fragment arising from the mis-inserted protein could be enriched by His pull-down (PD) using Ni-NTA resin and was lost upon Sec61 inhibition by ApraA. D, ΔG_app_ values are plotted for each TMD of the human GPCR family (831 in total). Violin plots are displayed with embedded box plots showing the median and interquartile range. The mean is listed beneath the graph. TMD7 of most GPCRs displays a high ΔG_app_ which may make them prone to translocation into the lumen if inappropriately inserted through Sec61.

Based on median fluorescence, improvement was ∼10% for TRPC6, AIG1 and MARCHF6, ∼15% for TRAM2 and α1BAR, and up to ∼20% for β1AR. Some multipass proteins such as CLCN3 were largely unaffected. As expected, the Sec61 substrate ASGR1 was strongly impaired by ApraA, whereas the EMC substrate SQS was unaffected. Thus, the biogenesis of a subset of multipass proteins can be pharmacologically improved by small molecule inhibitors. This is noteworthy because it is possible to develop substrate-selective inhibitors of Sec61^48,56–59^, and because even modest improvement in biogenesis or stability of some membrane proteins can have therapeutic benefit as illustrated dramatically with CFTR for cystic fibrosis^60,61^.

To investigate the specific basis of ApraA-mediated improved biogenesis, we analysed β1AR because its biogenesis has been reconstituted in vitro^8^, and because GPCRs are a major and physiologically important family of multipass proteins^62^. We found that under normal conditions, β1AR produced in vitro was mostly made in the correct topology as judged by glycosylation and protease-protection: the N-terminal tail was glycosylated, the loop between TMD5 and TMD6 was protease-digested to yield a TMD1-5 fragment, and an epitope at the C-terminus was protease-accessible for most nascent chains (Fig. 6B, 6C). In addition, a specific protease-protected C-terminal fragment was observed for ∼15% of nascent chains, and this product was not generated in the presence of ApraA. Based on its C-terminal protease-protection and size, this product represents β1AR whose hydrophilic TMD7 is translocated to the lumen.

Because production of this incorrect topology is sensitive to ApraA, it must arise from TMD6 engaging Sec61 followed by translocation of the entire downstream domain, including TMD7. The topologically correct majority population, which is made independently of Sec61, must arise from TMD6-TMD7 insertion as a unit behind Sec61. Thus, inappropriate triage of TMD6 to Sec61 results in an incorrect topology because TMD7 is too hydrophilic to stop translocation and insert into the lipid bilayer. Analysis of TMD hydrophobicity across all GPCRs (Fig. 6D) suggests that many of them might be prone to mis-triage and misfolding because TMD6 is often hydrophobic enough to engage Sec61 but TMD7 is too hydrophilic to stop translocation. Most multipass proteins have several TMDs of insufficient predicted hydrophobicity to insert through Sec61’s lateral gate^1,34^, putting them at risk of incorrect triage and failed biogenesis. Such proteins may therefore represent targets for improved biogenesis as a therapeutic strategy using substrate-selective Sec61 inhibitors.

## Discussion

We have defined the rules and mechanisms for co-translational triage of a nascent membrane protein between Sec61-independent and Sec61-dependent insertion routes. To accommodate the diversity of the membrane proteome^1,3^, the triage cues are based not on highly specific sequence elements, but on a combination of general features such as TMD spacing, polypeptide length, secondary structure, hydrophobicity, and flanking charge. A multi-factorial and progressive trigger for translocon switching makes the process somewhat imprecise. One consequence of inexact transitions is that TMDs can sometimes access and engage the incorrect insertion factor, leading to topologic errors. Identification of this mechanism of membrane protein misfolding revealed Sec61 inhibition as an unexpected strategy for correcting such errors.

When an RNC is first targeted to Sec61, it lacks the MPT. Stable recruitment of the MPT to RNCs requires a closed Sec61 channel and at least one semi-hydrophilic TMD in the membrane^26,41,44^. Sec61 is then clamped shut by two factors that contact it directly: PAT wedging between Sec61 and the ribosome and BOS engaging a lumenal hinge region of Sec61. Emergence of successive TMDs with short inter-TMD loops would result in successive insertion of TMD pairs into the lipid cavity defined by the MPT (Fig. 7A). Consistent with this model, the ribosome-MPT junction can house two TMDs and their short connecting loops without triggering displacement (Fig. 3G). Furthermore, insertion of closely spaced TMDs is not affected by ApraA^31^, and the newly inserted TMDs can be photo-crosslinked to GEL^42^. Insertion of the TMD pair would vacate the ribosome-MPT junction for the next pair, obviating the need for MPT displacement. This matches selective ribosome profiling data showing that the MPT remains ribosome-associated during synthesis of proteins lacking long inter-TMD loops^42,44^. 982 human multipass proteins, including 510 GPCRs, lack inter-TMD loops longer than 30 amino acids and would use this mechanism.

**Figure 7.**
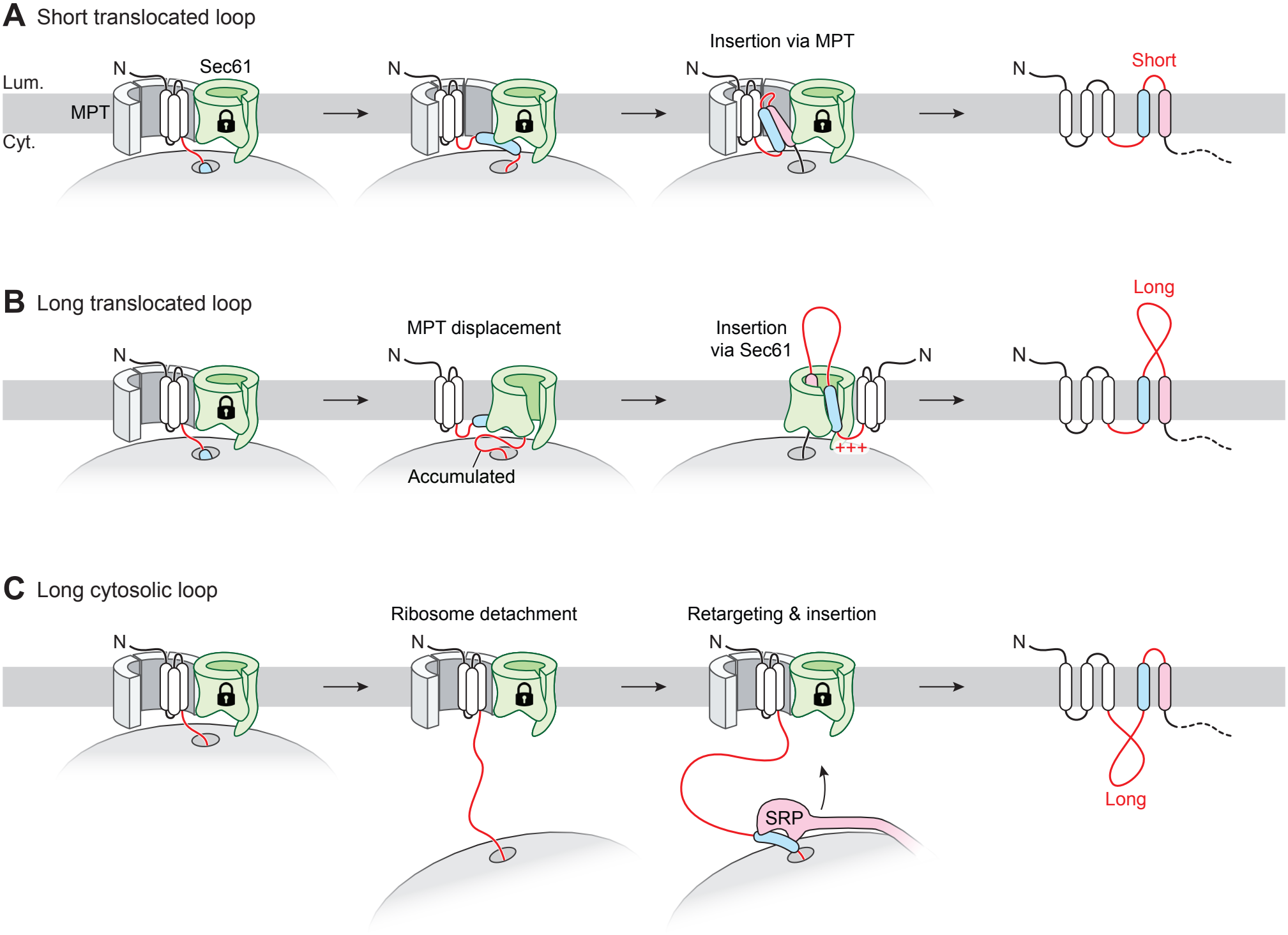
Model of nascent chain-triggered translocon switching. Features of the nascent chain that emerge from the MPT-docked ribosome influence triage of the next TMD(s) to the appropriate insertion machinery. The three most common scenarios that occur during multipass membrane protein biogenesis are shown. A, Downstream TMD pairs separated by short loops are inserted into the lipid cavity of the MPT. Access to Sec61 is prevent by the MPT. B, Downstream TMDs separated by a long loop use Sec61 for insertion. Accumulation of non-translocated polypeptide at the ribosome-MPT junction promotes MPT disengagement, relieving Sec61 inhibition. Positive charges in the flanking cytosolic loop enable the downstream TMD to engage Sec61 for long loop translocation. C, Long cytosolic loops induce ribosome detachment through the accumulation of non-translocated polypeptide. A TMD that emerges from a detached ribosome binds SRP and retargets the ribosome back to the membrane for TMD insertion.

By contrast, multipass proteins with an internal or C-terminal lumen-destined hydrophilic domain longer than ∼50 aa need to switch from using the MPT to using Sec61 (Fig. 7B). Such hydrophilic domains are necessarily preceded by a TMD that emerges into the ribosome-MPT junction. Access of the preceding TMD to Sec61’s lateral gate requires MPT displacement, which is triggered by accumulation of non-translocated hydrophilic polypeptide in the ribosome-MPT junction. Although MPT displacement is progressive, as monitored by crosslinking to CCDC47’s latch helices, it is largely complete by ∼40 aa of accumulation. Thus, Sec61 becomes accessible at a nascent chain length when the preceding TMD can insert into the lateral gate in a looped orientation^63^, but has not quite reached the limit for what is tolerable for Oxa1-family insertion.

We propose that the timing of translocon switching is entropically driven and is a direct consequence of the ribosome-translocon architecture. Treating the main accessible region of the ribosome-MPT junction as a rectangular box of 80 × 30 × 15 Å (i.e., 36,000 Å^3^), the estimated penalty of confining a 40 aa polymer would be ∼10 kcal/mol (depending on the polymer model used; see Methods). This cost is comparable to the free energy of dissociation for moderate to tight macromolecular interactions (e.g., +10.8 kcal/mol for a K_d_ of 12 nM for the ribosome-Sec61 interaction^64^). We therefore posit that the entropic penalty of non-translocated polypeptide accumulation is relieved by creating more space through changes in ribosome-translocon interactions. The loss of CCDC47 crosslinks and relief of Sec61 inhibition are consistent with MPT disengagement from the RNC (even though the MPT might continue to chaperone the substrate).

At the point of MPT disengagement, the TMD is located ∼30-40 aa outside the exit tunnel and is ideally positioned to directly engage Sec61’s lateral gate. Whether this engagement occurs or not depends on TMD hydrophobicity^65^ and its upstream flanking region (Fig. 2). Thus, MPT disengagement and Sec61 engagement are two successive and mechanistically separate steps relying on different cues: the first step depends on non-translocated polypeptide accumulation, whereas the second step depends on TMD hydrophobicity, absence of local helical structure, and a positive-inside charge. A long loop preceding the TMD (e.g., a 50 aa GS linker) also favours Sec61 engagement, presumably because the MPT is already displaced before the TMD emerges, giving the TMD unobstructed access to Sec61’s lateral gate. Sec61 engagement initiates translocation of the downstream domain. The engaged Sec61 channel disfavours MPT re-binding and favours OST recruitment for co-translational glycosylation of the loop that is now being translocated through Sec61^44^.

Emergence of a long hydrophilic cytosolic domain would initiate a similar set of events, except that MPT displacement would be followed (or perhaps occur concurrently with) ribosome detachment (Fig. 7C). The remainder of the cytosolic loop would be synthesised by a membrane-tethered (but not translocon-docked) ribosome until emergence of the next TMD. This would initiate SRP-mediated targeting and re-establishment of the ribosome-translocon complex, a relatively slow process amenable to steric perturbation by a cytosolic nanobody against the TMD-flanking region. For at least some substrates, the already-inserted TMDs may remain associated with the MPT, which would re-engage the ribosome upon re-targeting. In other cases, the MPT may not remain associated^44^, or might be chaperoned by EMC, which is recruited to the MPT during the insertion of some substrates^41^.

The three scenarios depicted in Fig. 7A-C explain the topologic situations for most known multipass membrane proteins. Appropriate switching is important because the MPT and Sec61 have different substrate preferences and limitations. Sec61-mediated insertion has a higher hydrophobicity threshold for TMD insertion than MPT^31,34,36^, whereas MPT-mediated insertion is restricted to TMDs with short translocated flanking domains^26,31^. Thus, inappropriate triage can lead to failed insertion. In the example characterised here, Sec61 access by certain TMD pairs can lead to insertion of the first TMD but translocation of the second. This could happen for pairs of TMDs in which the first is hydrophobic but the second is not, a situation found in many multipass proteins and in most GPCRs (especially the TMD6-TMD7 pair). Blocking Sec61 avoids this type of error, thereby improving overall biogenesis and illustrating that such triage errors occur in cells as they do in vitro.

Our model is broadly consistent with selective ribosome profiling of the MPT in mammalian cells and of SRP in yeast^42,44,50^. The mechanisms of translocon switching and ribosome detachment are likely to be similar in yeast given the conservation of the PAT complex and similar architecture of its MPT^66^. Although less well studied, the dynamics of bacterial SecY and YidC during the production of topologically complex membrane proteins may be similar to that seen for mammalian Sec61 and MPT. Consistent with this idea, bacterial SRP has been observed by selective ribosome profiling to engage internal TMDs of multipass proteins^67^. Furthermore, SecA has been suggested to facilitate co-translational translocation of long periplasmic domains of a multipass protein through SecY^68,69^, a process that necessarily requires ribosome detachment from SecY given their steric incompatibility^70^. Thus, translocon switching by the mechanisms described in this study may be broadly conserved across most or all organisms to accommodate the biogenesis of topologically complex multipass membrane proteins.

### Limitations of the study

The mechanistic analysis and conclusions rely substantially on variants of a single chimeric model construct. Although our extrapolation of these results to the membrane proteome is concordant with transcriptome-wide ribosome profiling studies, future biochemical analysis of additional substrates would help verify the generalisability of the findings. The proposed entropic mechanism is inferred from the correlation between chain length and displacement plus estimates based on the ribosome-MPT structure, and has not been measured directly. We could not directly test the requirement for a second round of SRP targeting without also perturbing the initial targeting step. CCDC47 displacement is used as a proxy for displacement of the entire MPT. This assumption is reasonable because Sec61 becomes fully accessible and CCDC47 is not solely responsible for keeping it shut. Our conclusions about the temporal order of events are based on a series of stalled RNCs that may not recapitulate all aspects of co-translational dynamics. Direct analysis of translocon dynamics during translation will be needed in the future.

## Acknowledgements

UK Medical Research Council (grant MC_UP_A022_1007 to R.S.H.) EMBO Postdoctoral Fellowship (ALTF 548-2023 to Z.Y.G).

## Author contributions

ZYG performed all experiments. ZYG and RSH conceived the project, designed experiments, and wrote the manuscript. RSH provided overall project guidance and supervision.

## Methods

### Constructs

All constructs were cloned using NEBuilder HiFi DNA Assembly (NEB) and mutagenesis was performed using the Q5 Site-Directed Mutagenesis Kit (NEB). Construct sequences were verified by Sanger sequencing or Nanopore sequencing.

### In vitro translation constructs

All constructs for in vitro translation (IVT) were cloned into a pSP64-based vector and were preceded by a SP6 promoter and a Xenopus globin 5’-UTR sequence. Prior to transcription, PCR was performed to produce a linearised DNA fragment containing only the region from the SP6 promoter to the end of the desired construct for use in transcription. See Tables 1 and 2 for details of PCR products. Early versions of the Rho(TMD1-3) construct were ordered as gene fragments from Integrated DNA Technologies (IDT). The constructs contained an N-terminal HA-tag followed by a glycosylation site (NGT), a *Bos taurus* Rhodopsin (Rho) segment containing TMD1-3, a cytosolic linker, *Homo sapiens* ASGR1 TMD (referred to as TMD4) and its downstream translocated segment. Mutagenesis and subcloning, as well as additional gene fragments from IDT and Twist Bioscience, were used to diversify the constructs. The ASGR1 N147Q mutation was always included (except in Fig. S5D) so that the C-terminal tail of the construct always contained only a single glycosylation site (N79).

To generate constructs containing both TMD4 and TMD5, an additional copy of the ASGR1 TMD was inserted 35 or 75 aa downstream of the first ASGR1 TMD (TMD4) to produce TMD5. To shorten the inter-TMD loop to 15 aa, a 20 aa segment was removed from the middle of the 35 aa inter-TMD loop. See Table 2 for exact residue ranges. For CCDC47 crosslinking experiments and native IP experiments in Fig. 3, 5 and S4 (excluding Fig. 3F), the N-terminal HA-tag was replaced with pPL-3×FLAG-VHP, containing the signal sequence of *Bos taurus* preprolactin (pPL), a 3×FLAG tag and the folded headpiece of *Gallus gallus* Villin-1 (VHP).

For CCDC47 crosslinking constructs, all cysteine residues except the engineered cysteine were mutated. This included C110A in Rho, C431A in MDR1 and C57L in ASGR1. C25 within the signal sequence (pPL) was not mutated because the signal sequence is removed during membrane insertion. C17 of the downstream uORF2 sequence was also not mutated as it was removed when generating PCR products for transcription (see below). Additionally, the C-terminal 30 aa before the stop codon was kept the same in all CCDC47 crosslinking constructs to ensure consistency of the local crosslinking environment. This 30-aa segment consisted of a cysteine residue (positioned 25 aa from the PTC) within a glycine-rich sequence (GGGGGCGG) followed by the 22-aa uORF2 stalling sequence from human cytomegalovirus gp48^71^. When the position of the cysteine was changed, the cysteine in the glycine-rich sequence was mutated to glycine. When generating PCR products for transcription and translation, the final six residues of uORF2 before the stop codon were replaced with AAMLKV, which simultaneously removes C17 of uORF2 and minimises peptidyl-tRNA hydrolysis during translation stalling^72^. When the cysteine was positioned 5 aa from the PTC, ACMLKV was used instead. Because all uORF2 stalling sequences were disrupted by replacement of its final six residues during PCR, translation stalling was instead achieved by the addition of 2 μM eRF1-AAQ during translation. For CCDC47 crosslinking of constructs stalled downstream of the 100 aa cytosolic MDR1 loop (Fig. 5C), three lysine residues were introduced near the C-terminus of the MDR1 loop (D445K, E448K, G449K) to maximise Sec61 engagement by TMD4.

For photo-crosslinking constructs, L51 in the middle of the ASGR1 TMD was replaced with an amber stop codon. The cytosolic linker was either derived from MDR1 or was a chimera of the 10 aa segment downstream of Rho TMD3 (aa 134-143) with the first 70 aa of Sec61β with mutations N36Q and C39S (abbreviated as Rho-β). Shorter versions of the Rho-β were made by truncating from the C-terminal side of the chimera. All photo-crosslinking experiments used truncated mRNA without a stop codon to induce translation stalling. The four residues before the truncation were replaced with MLKV to minimise peptidyl-tRNA hydrolysis during stalling^72^.

For ALFA-tag experiments, the 15-aa ALFA-tag (containing flanking proline residues)^55^ followed by two lysine residues were placed immediately upstream of TMD4. The two lysines were introduced to maximise Sec61 engagement by TMD4. For non-ALFA-tagged control, neither the ALFA-tag nor the two lysines were included. The β1AR construct for protease protection assays consisted of an N-terminal HA-tag, a glycosylation site, thermostabilised *Meleagris gallopavo* β1AR (ADRB1) TMD1-7^73^, followed by the first 69 residues of Sec61β with the N36Q mutation and a 6×His tag.

### Mammalian and bacterial expression constructs

Constructs for expression in HEK293 Flp-In T-REx cells were cloned into pcDNA5/FRT/TO (referred to as pcDNA5) and are listed in Table 3. GFP-P2A-RFP reporter constructs consisted of EGFP containing the monomerising mutation L221K (referred to as GFP), followed by the P2A ribosomal skipping sequence and mCherry (referred to as RFP). Genes were cloned either upstream of GFP or downstream of RFP to ensure both GFP and RFP are localised in the cytosol and to minimise disruption to the tagged protein. The ALFA nanobody (NbALFA) construct was ordered as a gene fragment from IDT and cloned into the BamHI site of pGEX-6P-1 (pGEX6-GST-3C-NbALFA), resulting in an N-terminal GST tag with a 3C cleavage site. The pRSET-A plasmid encoding eRF1-AAQ (pRSETA-TST-3C-eRF1-AAQ) contains an N-terminal Twin-Strep-tag (TST) followed by a 3C cleavage site and dominant-negative eRF1 with the G183A and G184A mutations (referred to as AAQ), which prevents peptidyl-tRNA hydrolysis during translation termination^74^. For both GST-3C-NbALFA and TST-3C-eRF1-AAQ, cleavage of the 3C site leaves a remnant GP sequence at the N-terminus.

**Table 3.** Mammalian and bacterial expression plasmids used in this study.

| **Name** | **Internal reference** |
|---|---|
| pcDNA5-CCDC47 | PJC49 |
| pcDNA5-CCDC47 M475C | ZYG551 |
| pcDNA5-GFP-P2A-RFP-TRPC6 | HW009 |
| pcDNA5-AIG1-GFP-P2A-RFP | ZYG1142 |
| pcDNA5-MARCHF6-GFP-P2A-RFP | ZYG1146 |
| pcDNA5-TRAM2-GFP-P2A-RFP | PJC102 |
| pcDNA5-α1BAR-GFP-P2A-RFP | ZYG1141 |
| pcDNA5-GFP-P2A-RFP-ASGR1 | PJC101 |
| pGEX6-GST-3C-NbALFA | ZYG424 |
| pRSETA-TST-3C-eRF1-AAQ | ZYG780 (from V. Ramakrishnan) |

### Cell culture

HEK293 Flp-In T-REx cells (Invitrogen) were cultured at 37 °C, 5% CO_2_ in Dulbecco’s modified Eagle’s medium supplemented with 10% (v/v) foetal bovine serum (HyClone) and were used for all cell-based experiments. CCDC47 knockout (KO) cells were generated previously^39^. CCDC47/TMCO1 double KO and CCDC47/TMCO1/NCLN triple KO cells were from R. J. Keenan (University of Chicago)^40^. Expi293F suspension cells (Gibco) were used to prepare crude ER membranes and were cultured at 37 °C, 8% CO_2_, 125 rpm in Expi293 Expression Medium (Gibco). All cell lines used in this study are listed in Table 4.

**Table 4.**
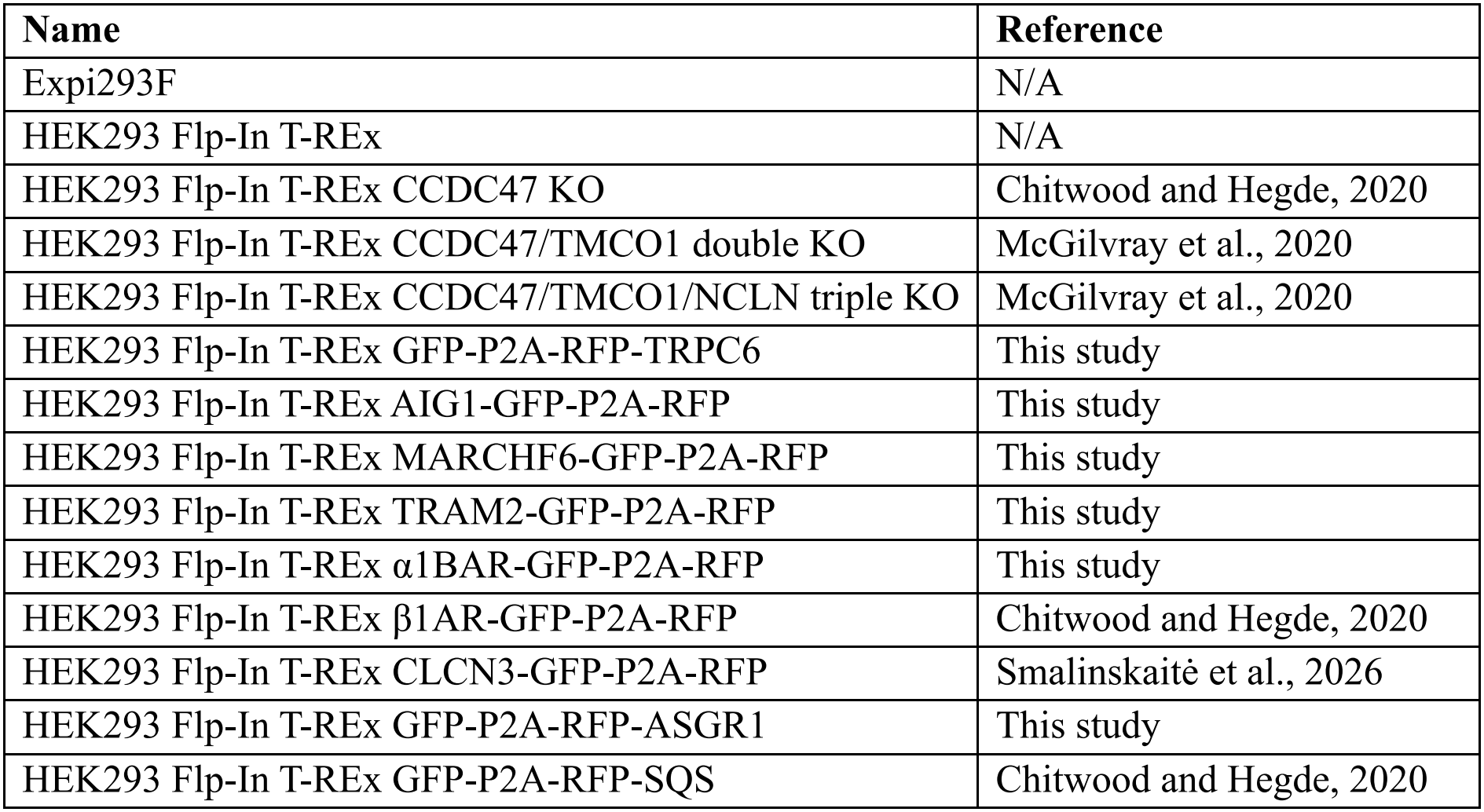
Cell lines used in this study.

### Transient transfections and stable cell line generation

All transient transfections were performed by lipofection using TransIT-293 Transfection Reagent (Mirus Bio, MIR 2700). To generate stable cell lines, HEK293 Flp-In T-REx cells were seeded at 500,000 cells/well in 6-well plates and transfected the following day with 0.1 µg pcDNA5-based construct and 0.9 µg pOG44. Two days after transfection, cells were transferred to 10-cm dishes and selected with 100 µg/mL Hygromycin B (Invitrogen, 10687010).

### Preparation of semi-permeabilised cells (SPCs)

2.5 million HEK293 Flp-In T-REx cells were seeded in a 10-cm dish two days prior to SPC preparation. For CCDC47 crosslinking experiments, CCDC47 KO cells were transiently transfected the following day with 5 µg pcDNA5-CCDC47 M475C or WT and induced with 1 µg/mL doxycycline for 18-24 h. Cells were collected, washed once with cold phosphate-buffered saline (PBS), then permeabilised in 1 mL physiologic salt buffer (PSB; 50 mM HEPES-KOH (pH 7.4), 100 mM KOAc, 2 mM Mg(OAc)_2_) containing 0.01% (w/v) digitonin for 10 min on ice. SPCs were then washed once with PSB and resuspended in 1 mL PSB. To digest endogenous mRNAs, a 500 µL aliquot of SPCs were incubated with 1 mM CaCl_2_ and 150 U/mL nuclease S7 (Roche, 10107921001) for 10 min on ice. 2 mM EGTA was added to stop the reaction, and the nuclease-treated SPCs were washed once with PSB and resuspended in 50 µL 0.5× PSB. SPCs were prepared fresh for each experiment.

### Preparation of crude ER membranes

Expi293F cells were grown in Expi293 Expression Medium (Gibco) to a density of ∼2 million cells/mL. Cells were then pelleted at 300 g for 8 min at 4 °C, washed with cold PBS, resuspended in 10× the cell volume of hypotonic buffer [20 mM HEPES-KOH (pH 7.4), 5 mM KCl, 1.5 mM MgCl_2_, 2 mM DTT and EDTA-free protease inhibitor cocktail (Roche)] and incubated for 15 min on ice. Cells were lysed on ice by 35 strokes using a Dounce homogeniser (Kontes, 100 mL, Pestle B). The lysate was diluted with 0.67 volumes of 20 mM HEPES-KOH (pH 7.4), 525 mM mannitol, 175 mM sucrose, 5 mM EDTA, 2 mM DTT and EDTA-free protease inhibitor cocktail (Roche) to reach final concentrations of 210 mM mannitol and 70 mM sucrose. The lysate was then centrifuged at 700 g for 30 min at 4 °C to remove the nuclei. The post-nuclear supernatant was centrifuged at 8,500 g for 10 min at 4 °C to pellet the membranes. Membranes were then washed once and resuspended in 20 mM HEPES-KOH (pH 7.4), 210 mM mannitol, 70 mM sucrose, 0.5 mM EDTA, 2 mM DTT and EDTA-free protease inhibitor cocktail (Roche) to an optical density at 280 nm of 20. Membranes were flash-frozen in liquid nitrogen and stored at −70 °C.

### In vitro transcription

DNA for in vitro transcription was prepared by PCR using Q5 DNA polymerase (NEB), amplifying from the SP6 promoter of the pSP64-based plasmid to the end of the desired construct. PCR products were separated by agarose gel electrophoresis and purified using the QIAquick Gel Extraction Kit (Qiagen). See Tables 1 and 2 for details of PCR products. Transcription reactions were for at least 1 h at 37 °C and contained 10 ng/µL PCR product, 0.4 U/µL SP6 RNA polymerase (NEB, M0207S) and 0.8 U/µL RNasin Ribonuclease Inhibitor (Promega, N211A) in 40 mM HEPES-KOH (pH 7.4), 6 mM MgCl_2_, 2 mM spermidine, 10 mM reduced glutathione, 0.5 mM ATP, 0.5 mM CTP, 0.5 mM UTP, 0.1 mM GTP and 0.333 mM m^7^G(5’)ppp(5’)G RNA Cap Structure Analog (NEB, S1404L).

### In vitro translation

Rabbit reticulocyte lysate (RRL; Green Hectares) was pre-digested with nuclease by adding 1 mM CaCl_2_ and 150 U/mL nuclease S7 (Roche, 10107921001) and incubating for 12 min at 25 °C. Digestion was stopped with 2 mM EGTA. In vitro translation reactions contained 34% (v/v) nuclease-digested RRL, 20 mM HEPES-KOH (pH 7.4), 2 mM MgCl_2_, 50 mM KOAc, 1 mM reduced glutathione, 0.3 mM spermidine, 40 µg/mL creatine kinase, 50 µg/mL pig liver tRNA, 12 mM creatine phosphate, 1 mM ATP, 1 mM GTP and 40 µM of each amino acid except methionine. For radiolabelling of nascent chains, 0.5 µCi/µL ^35^S-methionine (NEG709A005MC) was added. Where radiolabelling was not required, 40 µM unlabelled methionine was added instead. 10% (v/v) SPCs or crude ER membranes were added for insertion reactions. To inhibit Sec61, 2 µM Apratoxin A (ApraA) or an equivalent volume of DMSO (control) was included in the reaction. ApraA was obtained from V. O. Paavilainen (University of Helsinki). For the ALFA-tag experiment in Fig. 4H, 20 µM NbALFA or an equivalent volume of buffer (control) was included in the reaction. Purification of NbALFA is described below. For photo-crosslinking experiments, additional components were included during translation as described below. To stall translation, either PCR products truncated at the desired stalling site were used for in vitro transcription and translation, or the dominant-negative eukaryotic release factor 1 (eRF1-AAQ) was included at 2 µM during translation. Purification of eRF1-AAQ is described below. The specific stalling method is indicated in the figure legends. Translations were for 30 min at 32 °C for terminated constructs and constructs stalled using truncated mRNAs, or 20 min at 32 °C for constructs stalled using eRF1-AAQ.

For direct analysis following translation, total translation reactions or pelleted membranes were prepared in 2.5× sample buffer (SB; 1×: 50 mM Tris-HCl (pH 6.8), 1% (w/v) SDS, 10% (v/v) glycerol, 100 mM DTT, 0.02% (w/v) bromophenol blue), heated, then analysed by SDS-PAGE and autoradiography or western blotting. For PNGase F treatment, pelleted membranes were solubilised in 50 mM Tris-HCl (pH 8.0), 0.5% (w/v) SDS, heated, then diluted 2-fold into GlycoBuffer 2 (NEB) containing 1% (v/v) NP-40 and 25 U/µL PNGase F (NEB, P0704L). Reactions were incubated for 1 h at 37 °C, then prepared in 2.5× SB, heated, and analysed by SDS-PAGE and autoradiography.

### Crosslinking

For CCDC47 crosslinking experiments, membranes were pelleted after in vitro translation and resuspended in RNC buffer (50 mM HEPES-KOH (pH 7.4), 100 mM KOAc, 5 mM Mg(OAc)_2_) to half the original volume and divided into 10 µL aliquots. 250 µM bis-maleimidoethane (BMOE, Thermo Scientific) or an equivalent volume of DMSO (control) was added to each aliquot and incubated for 30 min on ice. Crosslinking reactions were quenched with 20 mM DTT, then treated with RNase A solution (50 µg/mL RNase A, 10 mM EDTA, 0.05% (w/v) SDS) for 15 min on ice to digest the tRNA. For direct analysis, samples were prepared in 2.5× SB, heated, then analysed by SDS-PAGE and autoradiography. For denaturing IP following crosslinking and RNase A treatment, see below.

For site-specific photo-crosslinking, the UV-reactive amino acid p-benzoyl-L-phenylalanine (Bpa) was incorporated into nascent chains by amber suppression during in vitro translation in the presence of 100 µM Bpa, 5 µM *Geobacillus stearothermophilus* Tyr tRNA (CUA anticodon) and 0.25 µM Bpa Tyr-tRNA synthetase. Following in vitro translation, membranes were pelleted and resuspended in RNC buffer to half the original volume. Samples were placed on ice ∼10 cm below a 365 nm UV lamp (UVP Blak-Ray B-100AP) and irradiated for 10 min. Crosslinked samples were treated with RNase A solution for 15 min on ice to digest the tRNA, then either subjected to denaturing IP as described below or prepared in 2.5× SB, heated, then analysed by SDS-PAGE and autoradiography.

### Sucrose gradient centrifugation

UV-irradiated membranes were pelleted and solubilised in RNC buffer containing 1% (w/v) digitonin for ∼20 min on ice. Debris was removed by centrifugation at 21,000 g for 10 min at 4 °C, and the supernatant was used for sucrose gradient centrifugation below. For input samples, an aliquot of the supernatant was treated with RNase A for 15 min on ice to digest the tRNA, prepared in 1× SB, heated, then analysed by SDS-PAGE and autoradiography.

Sucrose gradients were prepared in 7×20 mm thick-wall polycarbonate tubes (Beckman Coulter, 343775). 40 µL aliquots of 50%, 40%, 30%, 20% and 10% (w/v) sucrose in RNC buffer containing 0.1% (w/v) digitonin were layered sequentially to produce a final 200 µL 10-50% sucrose gradient. Gradients were left to equilibrate for ∼1 h at 4 °C prior to use. 20 µL of solubilised membrane supernatant was layered on top of the gradient, then centrifuged using a TLS-55 rotor (Beckman Coulter) at 55,000 rpm for 30 min at 4 °C on slowest acceleration and deceleration settings. Eleven 20 µL fractions were collected from top to bottom and treated with RNase A solution for 15 min on ice to digest the tRNA. Samples were prepared in 1× SB, heated, then analysed by SDS-PAGE and autoradiography.

### Immunoprecipitation

For denaturing IPs, crosslinked and RNase A-treated membranes were solubilised in either 1× SB or 100 mM Tris-HCl (pH 8.0), 1% (w/v) SDS and heated at 95 °C for 5 min. Samples were then diluted at least 10-fold into IP buffer (50 mM HEPES (pH 7.4), 100 mM NaCl, 1% (v/v) Triton X-100) to a total of 1 mL. For SRP54 IPs, each sample contained 10 µL Protein G resin (Thermo Scientific, 20397) with 1 µg mouse anti-SRP54 antibody (BD Biosciences, 610941). For CCDC47 and Sec61β IPs, each sample contained 10 µL Protein A resin (Repligen, CA-PRI-1000) with either 2 µg rabbit anti-CCDC47 antibody (Bethyl Laboratories, A305-100A) or 1 µL rabbit anti-Sec61β antibody^75^. To enrich glycosylated proteins, 10 µL Concanavalin A (ConA) Sepharose 4B (Cytiva, 17-0440-03) was used instead. Samples were incubated for 3 h at 4 °C with end-over-end rotation. Resin was then washed three times with 1 mL IP buffer, prepared in 2.5× SB, heated, and analysed by SDS-PAGE and autoradiography. If samples were analysed alongside PNGase F-digested samples, 1× SB was used instead. For PNGase F treatment, samples were eluted from the resin with 10 µL 0.5× SB, heated, then diluted 2-fold into GlycoBuffer 2 (NEB) containing 1% (v/v) NP-40 and 25 U/µL PNGase F (NEB, P0704L). For untreated samples, PNGase F was not included. Reactions were incubated for 1 h at 37 °C, then prepared in 1× SB, heated, and analysed by SDS-PAGE and autoradiography.

For the FLAG IP experiment in Fig. 5A, SPCs from 200 µL translation reactions were pelleted, washed once with RNC buffer, then solubilised in 200 µL RNC buffer containing 1% (w/v) digitonin and EDTA-free protease inhibitor cocktail (Roche) for ∼20 min on ice. Cell debris was removed by centrifugation at 21,000 g for 10 min at 4 °C. The supernatant was diluted to a total volume of 1 mL with RNC buffer containing EDTA-free protease inhibitor cocktail (Roche) and 10 µL anti-FLAG M2 affinity gel (Sigma-Aldrich, A2220). Samples were incubated for 2 h at 4 °C with end-over-end rotation. Resin was then washed three times with 1 mL RNC buffer containing 0.1% (w/v) digitonin and treated with RNase A solution for 15 min on ice to digest the tRNA. Samples were prepared in 2.5× SB, heated, and analysed by SDS-PAGE and western blotting.

For the CCDC47 IP experiment in Fig. S3A, WT or CCDC47 KO cells were seeded at 500,000 cells/mL in 6-well plates and transiently transfected the following day with 1 µg pcDNA5-CCDC47 WT or M475C, or empty pcDNA5 vector. Expression was induced with 1 µg/mL doxycycline for 18-24 h before harvesting. Cells from each well were solubilised in 200 μL PSB containing 1% (w/v) digitonin and EDTA-free protease inhibitor cocktail (Roche) and incubated for ∼20 min on ice. Cell debris was removed by centrifugation at 21,000 g for 10 min at 4 °C. Protein concentrations were equalised based on absorbance at 280 nm. 200 μL of each sample was then diluted to a total volume of 1 mL with PSB containing EDTA-free protease inhibitor cocktail (Roche), 10 µL Protein A resin (Repligen, CA-PRI-1000) and either 1 µg rabbit anti-CCDC47 antibody (Bethyl Laboratories, A305-100A) or non-immune IgG. Samples were incubated for 2 h at 4 °C with end-over-end rotation. Resin was then washed three times with 1 mL PSB containing 0.1% (w/v) digitonin, prepared in 2.5× SB, heated, and analysed by SDS-PAGE and western blotting.

### Western blotting

Samples were separated by SDS-PAGE and transferred to 0.2 μm nitrocellulose membranes (Bio-Rad, 1620112) at 100 V for 50 min. Membranes were blocked for 1 h in 5% (w/v) skim milk in PBS containing 0.1% (v/v) Tween-20 (PBS-T), then incubated with primary antibodies in PBS-T containing 5% (w/v) skim milk overnight at 4 °C. Primary antibodies used for western blotting are mouse anti-FLAG M2-HRP (1:10,000; Sigma-Aldrich, A8592), rabbit anti-Sec61β (1:5,000)^75^, rabbit anti-RPL8 (1:10,000; Abcam, ab169538), rabbit anti-TMCO1 (1:2,000; Abcam, ab220729), rabbit anti-TMEM147 (1:2,000; Invitrogen, PA5-95876), rabbit anti-Asterix (1:2,000; Invitrogen, PA5-66788), rabbit anti-CCDC47 (1:10,000; Bethyl Laboratories, A305-100A) and rabbit anti-calnexin (1:5,000; Enzo Biochem, ADI-SPA-860-F). Membranes were then washed with PBS-T and incubated in goat anti-rabbit HRP secondary antibody (1:5,000; Jackson ImmunoResearch Laboratories, 111-035-003) in PBS-T containing 5% (w/v) skim milk for 1 h at room temperature. When blotting samples from the CCDC47 IP, Clean-Blot IP Detection Reagent (HRP) (1:500; Thermo Scientific, 21230) was used instead to minimise detection of heavy and light chain fragments from the IP. No secondary antibody incubation was performed when anti-FLAG M2-HRP was used. Membranes were further washed with PBS-T, then imaged on a ChemiDoc MP Imaging System (Bio-Rad) following incubation with SuperSignal West Pico PLUS Chemiluminescent Substrate (Thermo Scientific, 34578) or SuperSignal West Atto Ultimate Sensitivity Substrate (Thermo Scientific, A38555).

### Protease protection assay

Following in vitro translation, crude ER membranes were pelleted at 21,000 g for 2 min at 4 °C, resuspended in PSB to half the original volume, and divided into aliquots. Aliquots were either left untreated or incubated with 0.5 mg/mL Proteinase K (PK) with or without 0.5% Triton X-100 for 1 h on ice in a total volume of 10 μL. To stop the reaction, PMSF was added to a final concentration of 2.5 mM, and the entire reaction was immediately transferred to 90 µL of pre-heated 100 mM Tris-HCl (pH 8.0), 1% (w/v) SDS and heated at 95 °C for a further 5 min. A 5 μL aliquot was prepared in 2.5× SB as an input sample and analysed by SDS-PAGE and autoradiography. The remaining sample was diluted to a total of 1 mL with PD buffer (PBS supplemented with 250 mM NaCl, 0.5% (v/v) Triton X-100 and 10 mM imidazole) containing 10 μL Ni-NTA agarose (Invitrogen, R90115) and allowed to incubate for 2 h at 4 °C with end-over-end rotation. Resin was washed three times with 1 mL PD buffer, then prepared in 2.5× SB, heated, and analysed by SDS-PAGE and autoradiography.

### Expression and purification of recombinant proteins

The plasmid pGEX6-GST-3C-NbALFA was transformed into One Shot BL21(DE3) *Escherichia coli* cells (Invitrogen). Cells were grown in 2×YT medium containing 100 µg/mL ampicillin (Formedium) at 37 °C to an optical density at 600 nm of 0.6-0.8. Protein expression was induced with 200 μM isopropyl β-D-1-thiogalactopyranoside (IPTG) and cells were grown overnight at 18 °C. Cells were harvested at 5,000 g for 15 min at 4 °C and stored at −70 °C. Cells were thawed and resuspended in 50 mM Tris-HCl (pH 8.0), 300 mM NaCl supplemented with EDTA-free protease inhibitor cocktail (Roche). All downstream steps were performed at 4 °C. Cells were lysed by sonication using a Sonics VCX750, then centrifuged at 44,000 g for 30 min to pellet the cell debris. The supernatant was incubated with Glutathione Sepharose 4B resin (Cytiva) for 2 h. Resin was washed with 50 mM Tris-HCl (pH 8.0), 300 mM NaCl, then incubated overnight with GST-3C protease to remove the GST tag from NbALFA. The cleaved protein was collected and concentrated using an Amicon Ultra-15 centrifugal filter (3 kDa MWCO; Millipore), then further purified by size exclusion chromatography using a HiLoad 16/60 Superdex 75 pg column (Cytiva) in 25 mM Tris-HCl (pH 8.0), 100 mM NaCl. Fractions containing monomeric NbALFA were pooled, concentrated using an Amicon Ultra-4 centrifugal filter (3 kDa MWCO; Millipore), flash-frozen in liquid nitrogen, and stored at −70 °C.

The plasmid pRSETA-TST-3C-eRF1-AAQ was transformed into One Shot BL21(DE3) *Escherichia coli* cells (Invitrogen). Cells were grown in 2×YT medium containing 100 µg/mL ampicillin (Formedium) at 37 °C to an optical density at 600 nm of 0.6-0.8. Protein expression was induced with 500 μM IPTG and incubated at 37 °C for a further 4 h. Cells were harvested at 5,000 g for 15 min at 4 °C and stored at −70 °C. Cells were thawed and resuspended in 50 mM Tris-HCl (pH 8.0), 300 mM NaCl, 1 mM EDTA, 5% (v/v) glycerol, 1 mM DTT supplemented with EDTA-free protease inhibitor cocktail (Roche). All downstream steps were performed at 4 °C. Cells were lysed by sonication using a Sonics VCX750, then centrifuged at 44,000 g for 30 min to pellet the cell debris. The supernatant was passed through Strep-Tactin Sepharose resin (IBA) by gravity flow. Resin was washed with purification buffer, then incubated overnight with GST-3C protease to remove the TST from eRF1-AAQ. Glutathione Sepharose 4B resin (Cytiva) was added and incubated for a further 2 h to capture and remove the GST-3C protease. The cleaved protein was collected and concentrated using an Amicon Ultra-15 centrifugal filter (10 kDa MWCO), then further purified by size exclusion chromatography using a HiLoad 16/600 Superdex 200 pg column (Cytiva) in 20 mM HEPES-KOH (pH 7.4), 100 mM KOAc, 5% (v/v) glycerol, 1 mM DTT. Fractions containing monomeric eRF1-AAQ were pooled, concentrated using an Amicon Ultra-15 centrifugal filter (30 kDa MWCO; Millipore), flash-frozen in liquid nitrogen, and stored at −70 °C.

### Flow cytometry

For transient α1BAR-GFP-P2A-RFP reporter expression, WT and CCDC47 KO cells were seeded at 500,000 cells/well in 6-well plates. Cells were transiently transfected the following day with 0.2 μg pcDNA5-α1BAR-GFP-P2A-RFP together with 0.8 μg pcDNA5-CCDC47 WT or M475C, or empty pcDNA5 vector, and induced with 1 µg/mL doxycycline for 18-24 h. For stable reporter-expressing cells, cells were seeded at 200,000 cells/well in 12-well plates. Two days later, cells were treated with 1 µg/mL doxycycline and 200 nM ApraA (or an equivalent volume of DMSO) for 6 h prior to cell collection and analysis. For both transiently transfected and stable cell lines, cells were detached in PBS containing 0.02% (w/v) EDTA, pelleted, then resuspended in PBS containing 10% (v/v) foetal bovine serum (HyClone) and 1 µg/mL DAPI. Cells were then passed through a 70 µm cell strainer and analysed on an LSRFortessa (BD Biosciences). Data were processed in FlowJo (v10.10.0) using the gating strategy shown in Fig. S3C. At least 50,000 gated cells were used for downstream analysis. For experiments in Fig. 6A, the GFP:RFP and RFP:GFP ratios for the non-ApraA-treated samples were rescaled so that the mode of each distribution was ∼1. The same scaling was applied to the corresponding ApraA-treated samples. Frequency distributions for the ratios were then plotted using a bin of 0.02 over the range 0-2 in GraphPad Prism (v11.0.0).

### Cytosolic cavity volume estimation

The cryo-EM structure of the ribosome-docked MPT (PDB 7TUT)^26^ was used to estimate the volume of the cytosolic cavity at the ribosome-MPT junction. Membrane boundaries for the MPT were calculated using the PPM 3.0 Web Server^76^, then modelled as explicit carbon atoms to use as a boundary for cavity detection. Cytosolic cavity detection and volume calculation was performed using pyKVFinder (v0.9.5)^77^. Initial cavity detection was limited to a 100 × 100 × 40 Å box (*x*×*y*×*z*) positioned just below the cytosolic membrane boundary, with the *x*-*y* plane parallel to the membrane and the *z*-axis perpendicular to the membrane.

One *x*-*z* face and one *y*-*z* face of the box was positioned to pass through the GEL-BOS and BOS-Sec61 junctions, respectively, to restrict cavity detection to within the cytosolic cavity. For initial cavity detection, the following settings were used: inner probe radius 4.8 Å; outer probe radius 10 Å; grid spacing 2 Å; volume cutoff 10,000 Å^3^, removal distance 2.4 Å. Because initial cavity detection required an exceptionally large inner probe radius, pyKVFinder was rerun with an updated inner probe radius of 1.4 Å and a grid spacing of 1 Å, and the coordinates of the initial detected cavity (specified as carbon atoms) was used as a ‘ligand’ with a ligand cutoff of 5 Å to specify the approximate location for cavity volume calculation. The volume of the detected cytosolic cavity was ∼43,000 Å^3^.

### Entropic penalty calculation

To estimate the entropic free-energy penalty of confinement of an unfolded polypeptide within the ribosome-MPT junction, the main accessible region of the junction (∼85% of the entire accessible region) was approximated as a rectangular box measuring 80 × 30 × 15 Å, corresponding to a volume of 36,000 Å^3^. The exposed, disordered nascent chain was modelled as an untethered polymer, whose radius of gyration (*R_g_*) was estimated from the number of amino acids (*N*) using the experimentally determined scaling relationship^78^:

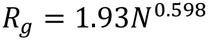

where *R_g_* is expressed in Å. The root-mean-square end-to-end distance (*R_ee_*) was then estimated using the ideal Gaussian-chain relationship:

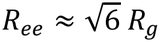

The fraction of accessible conformations (*f*) for a polypeptide confined within a rectangular box of length *L*, width *W* and height *H* was estimated using the first-mode approximation:

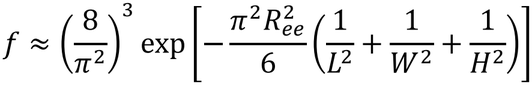

The entropic free-energy penalty of confinement (*ΔG_conf_*) was then calculated from the fraction of accessible conformations:

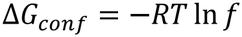

where *R* is the universal gas constant. For comparison, the free-energy penalty of ribosome detachment from Sec61 (*ΔG*°*_detach_*) was estimated using the experimentally determined dissociation constant for the ribosome-Sec61 interaction (*K_d_* = 12 nM)^79^:

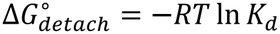

### Gel band quantifications

Gel bands were quantified after background subtraction in Bio-Rad Image Lab (v6.0.1). The total inserted population was calculated by summing the intensities of the singly and doubly glycosylated bands. Percentage insertion of TMD4 was calculated by dividing the intensity of the doubly glycosylated band by the total inserted population. Percentage change was determined by dividing the difference in TMD4 insertion between the treated and untreated samples by the TMD4 insertion in the untreated sample.

---

**Figure S1.**
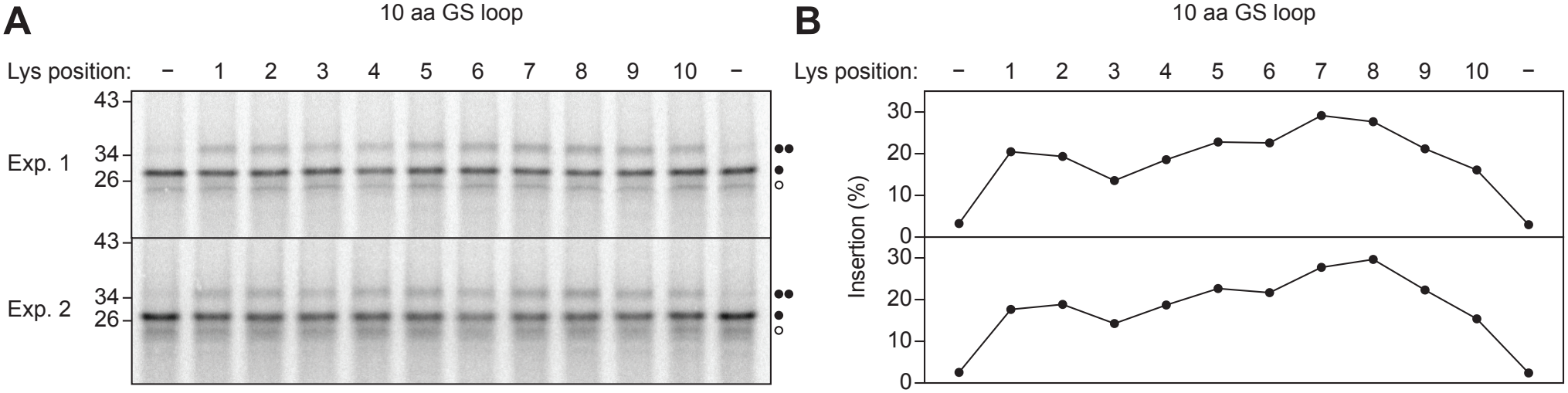
Relationship between positive charge position and insertion. A, Insertion of Rho(TMD1-3) constructs containing a 10 aa cytosolic GS loop between TMD3 and TMD4 and a long (100 aa) downstream tail. A single lysine residue was included at each position of the GS loop. Crude ER membranes in total translation reactions were analysed. Two independent experiments are shown. B, The percentage insertion of TMD4 for each lysine position in the 10 aa cytosolic GS loop in A is plotted.

**Figure S2.**
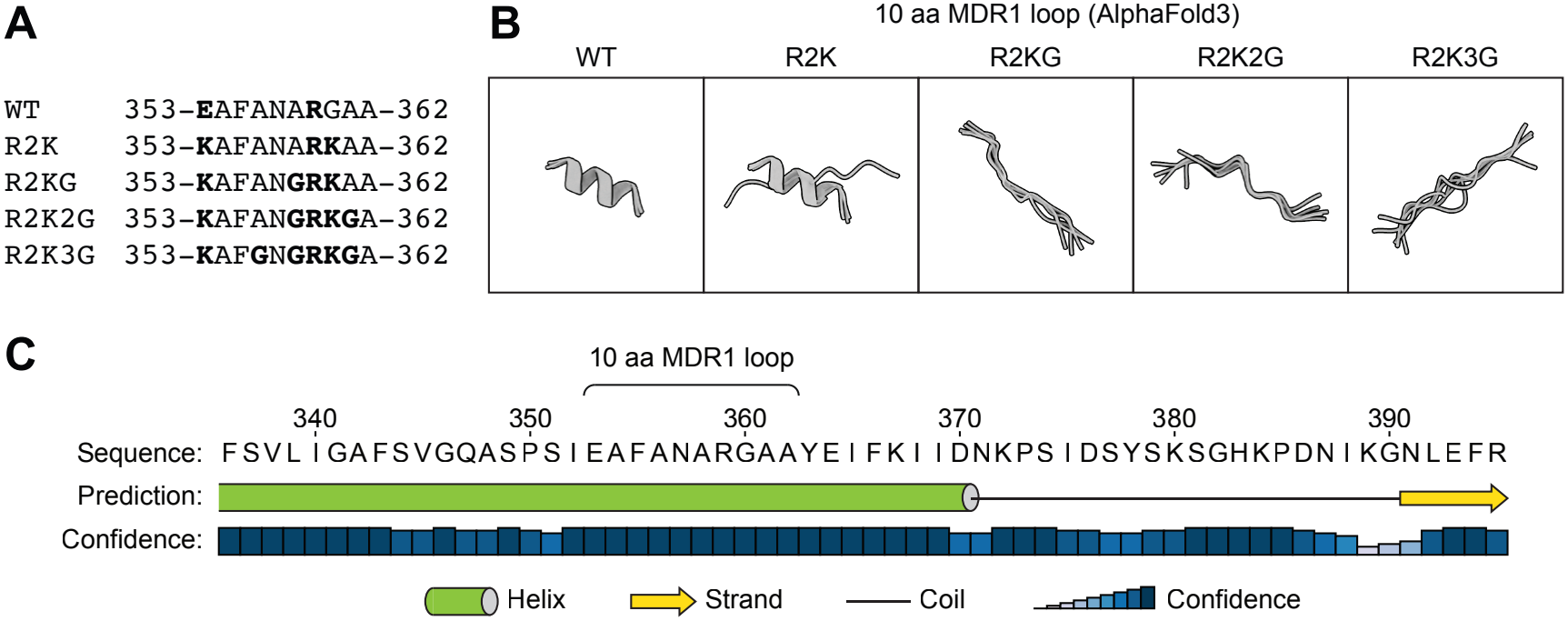
Structure of the 10 aa cytosolic MDR1 loop. A, Sequence of the 10 aa cytosolic MDR1 loop, derived from residues 353-362 of *Homo sapiens* MDR1. The WT sequence contains a single negative charge (E353) and a single positive charge (R359), resulting in a net charge of zero. To generate a net charge of +3, the two mutations, E353K and G360K, were introduced (called R2K). To disrupt the helical structure of the loop, the glycine mutations A358G, A361G and A356G were introduced sequentially to generate the R2KG, R2K2G and R2K3G variants. All charged or mutated residues are highlighted in bold. B, AlphaFold3 structure predictions of the 10 aa cytosolic MDR1 loop variants shown in A. For each sequence, five predictions are superimposed and displayed. C, Secondary structure prediction of the region of MDR1 containing the 10 aa cytosolic MDR1 loop. The region corresponding to the 10 aa MDR1 loop is indicated and is confidently predicted to be helical. The prediction was generated using the PSIPRED (v4.0) via the PSIPRED Workbench web server (https://bioinf.cs.ucl.ac.uk/psipred/).

**Figure S3.**
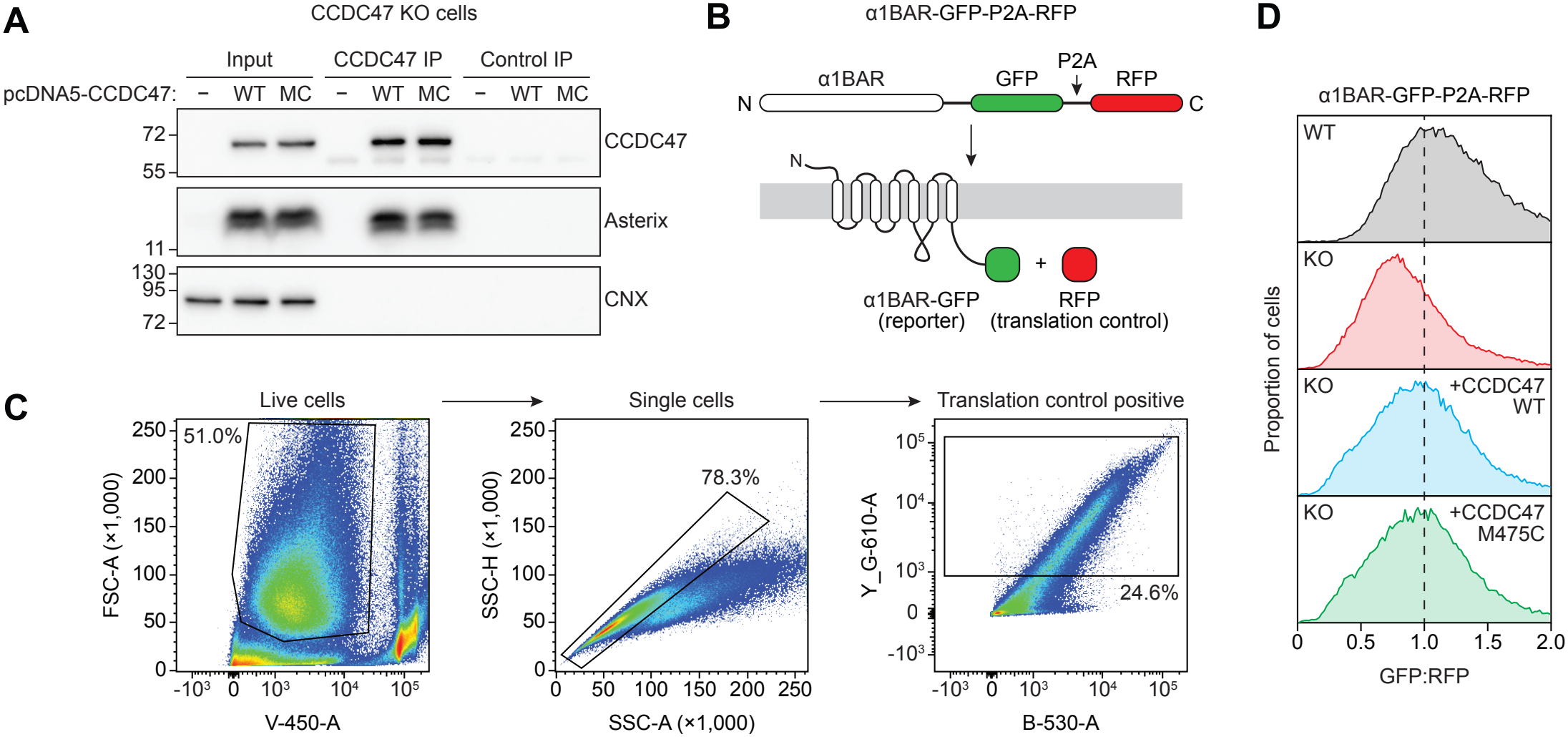
Functionality of the CCDC47 M475C mutant. A, CCDC47 KO cells transiently transfected with CCDC47 WT or M475C (labelled as MC) were lysed and subjected to immunoprecipitation (IP) with anti-CCDC47 antibodies or non-immune IgG (control). Western blotting confirmed that both CCDC47 WT and M475C could form a complex with endogenous Asterix. B, Schematic of the α1BAR-GFP-P2A-RFP reporter construct. The construct contains a P2A ribosomal skipping sequence that generates two separate polypeptides, α1BAR-GFP and RFP. RFP serves as an internal translation control, allowing the GFP:RFP ratio to provide a readout of α1BAR stability. C, Gating strategy for flow cytometry experiments. A representative gating strategy is shown from the WT cells expressing the α1BAR-GFP-P2A-RFP reporter construct in D. Cells were gated sequentially for live cells using DAPI (V-450-A) and forward scatter area (FSC-A), single cells using side scatter area (SSC-A) and side scatter height (SSC-H), and translation control positive cells (RFP in this instance). For flow cytometry experiments using stable cell lines in Fig. 6A, gating for translation control positive cells was unnecessary and therefore omitted. The GFP:RFP or RFP:GFP ratios for the final gated population of cells were then plotted as a histogram. See Methods for details. D, Flow cytometry experiments assessing α1BAR stability. α1BAR-GFP-P2A-RFP was co-transfected with either CCDC47 WT or M475C or an empty vector control into WT or CCDC47 KO cells. Expression was induced for ∼24 h, then analysed by flow cytometry. While CCDC47 KO destabilised α1BAR (red) compared with WT cells (black), re-expression of either CCDC47 WT (blue) or CCDC47 M475C (green) could partially rescue α1BAR expression to a similar extent.

**Figure S4.**
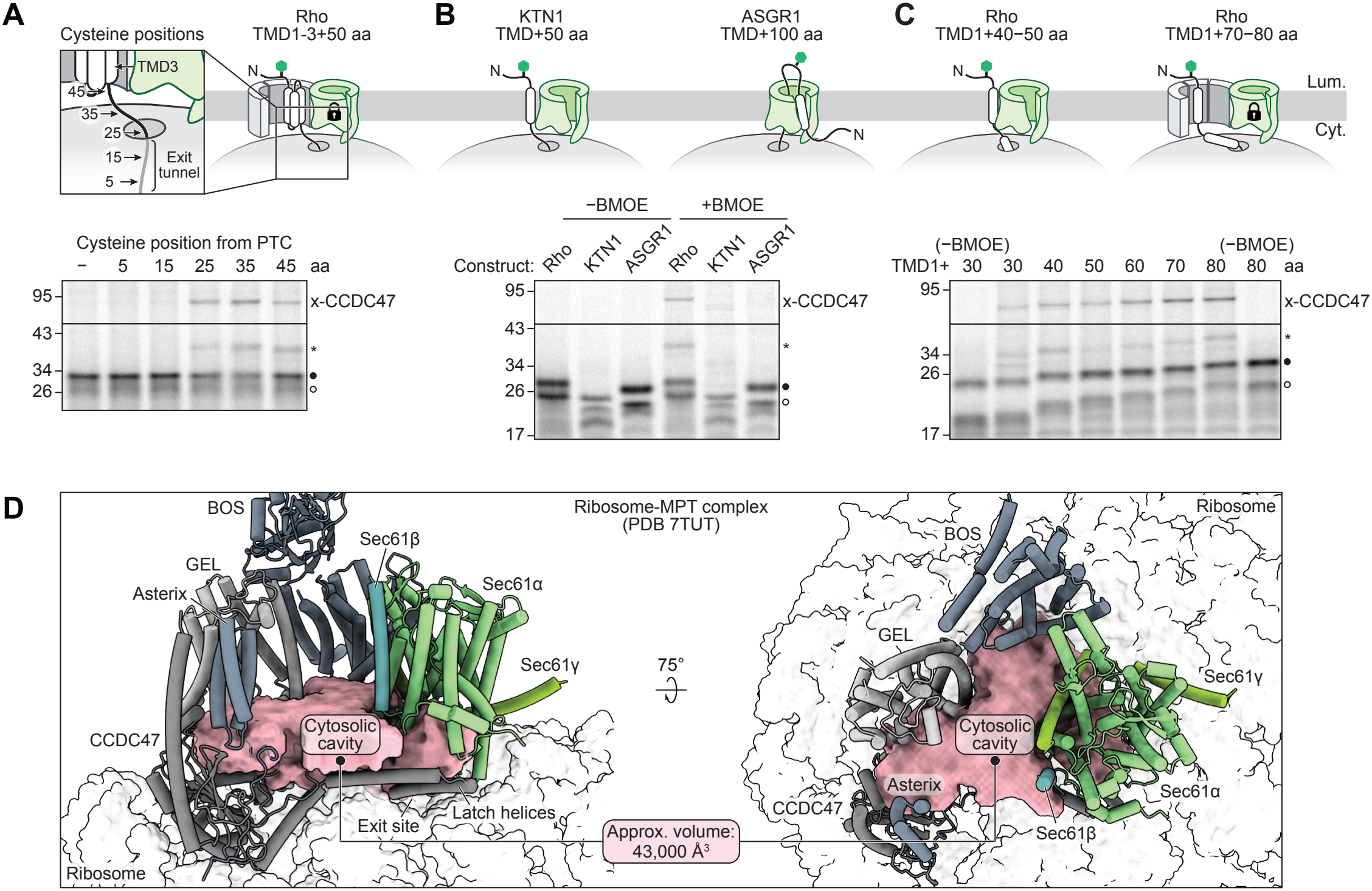
Additional characterisation of CCDC47 crosslinking. A, The effect of nascent chain cysteine position on CCDC47 crosslinking. Rho(TMD1-3) constructs were translated in RRL in the presence of SPCs containing CCDC47 M475C and stalled 50 aa downstream of TMD3 using eRF1-AAQ (see Fig. 3 and Methods). Pelleted SPCs were crosslinked with BMOE, and the resulting samples were analysed by SDS-PAGE and autoradiography. The position of the cysteine residue was varied within the 50 aa segment downstream of TMD3 or the cysteine was removed entirely (see top schematic). CCDC47 crosslinks were absent when the cysteine was within the ribosome exit tunnel (5 and 15 aa from the PTC) but appeared when the cysteine was exposed outside the ribosome (25, 35 and 45 aa from the PTC). Asterisk indicates Sec61β crosslink. B, CCDC47 crosslinking was performed as in A, but using either Rho stalled 50 aa downstream of TMD3, KTN1 stalled 50 aa downstream of its TMD, or ASGR1 stalled 100 aa downstream its TMD (see top schematic). The cysteine was positioned 25 aa from the PTC. See Tables 1 and 2 for construct details. The CCDC47 crosslink could be seen for Rho but was weak or absent for the single-pass proteins KTN1 and ASGR1. C, Monitoring PAT complex recruitment during translation downstream of Rho TMD1. CCDC47 crosslinking was performed as in A with the cysteine positioned 25 aa from the PTC. Intensity of CCDC47 crosslinks reached a maximum when the construct was stalled 70 and 80 aa downstream of TMD1. D, Volume estimation of the cavity at the ribosome-MPT junction. The cryo-EM structure of the ribosome-MPT complex (PDB 7TUT) was used for cavity detection and volume estimation using pyKVFinder. See Methods for details. The structure is shown as two views, an oblique side view (left) and a top view (right). In the top view, the luminal domain of NCLN of the BOS complex is hidden for clarity. The ribosome is shown as a white silhouette. The detected cavity at the ribosome-MPT junction is displayed as a pink surface and is calculated to have a volume of ∼43,000 Å^3^.

**Figure S5.**
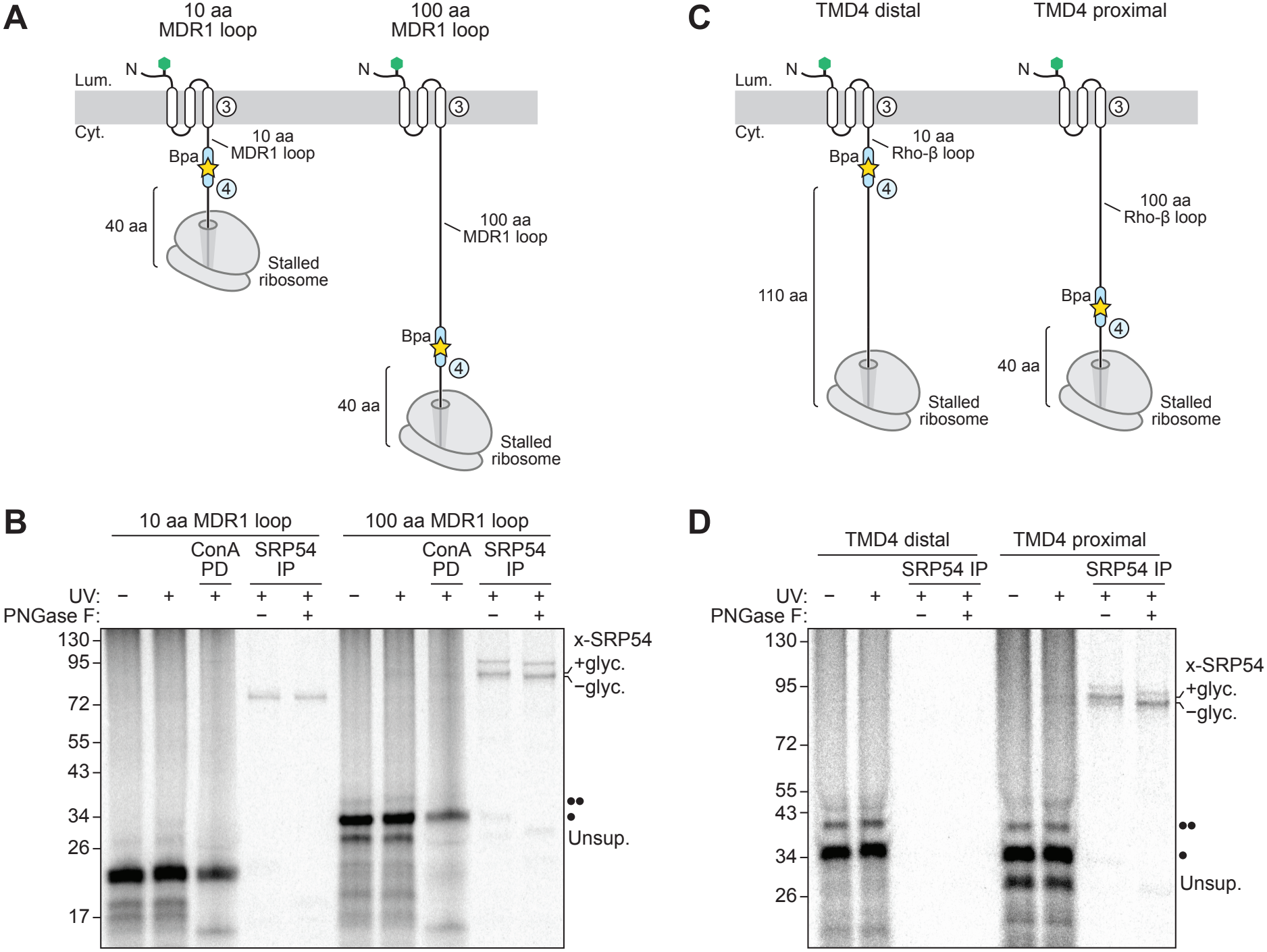
Additional characterisation of the SRP54 crosslink. A, Diagram depicting the two Rho(TMD1-3) constructs used for this photo-crosslinking experiment. Constructs contained either the 10 aa or 100 aa cytosolic MDR1 loop between TMD3 and TMD4. B, Constructs in A were translated in RRL in the presence of crude ER membranes and stalled 40 aa downstream of TMD4 using truncated mRNAs. Pelleted membranes were irradiated under a UV lamp, solubilised under denaturing conditions, then subjected to either a Concanavalin A (ConA) pull-down (PD) to enrich for glycosylated proteins or an IP using anti-SRP54 antibodies. Crosslinking of SRP54 to the inserted nascent chain population was only seen for the construct containing the 100 aa MDR1 loop. C, D, As in A,B, but using Rho(TMD1-3) constructs where the Bpa-containing TMD4 was changed from a proximal position (40 aa from the PTC) to a distal position (110 aa from the PTC). SRP54 IPs in D confirm that SRP only binds TMD4 in its proximal position outside the ribosome exit site.

